# Implications for Greenhouse Gas Emissions based on Microbial Communities and Functional Potential in Nonsewered Wastewater during Storage

**DOI:** 10.64898/2026.12.15.774285

**Authors:** Kelsey Shaw, Jean-Claude Walser, Charles B. Niwagaba, Caetano C. Dorea, Linda Strande

## Abstract

Despite the global relevance, the connection between greenhouse gas emissions (GHG) and microbial communities in wastewater that is stored in septic and holding tanks prior to transport to treatment, remains poorly characterized. Anaerobic degradation takes place during storage, yet the methanogenic pathways responsible for methane (CH_4_) production are not known. This study combined amplicon sequencing and shotgun metagenomics of septic tanks in Southern Coastal British Columbia, Canada (n=18) and holding tanks in Kampala, Uganda (n=19) to characterize both the taxonomic composition and functional gene potential of the microbiomes in stored wastewater. Results showed similarly abundant community members at the phylum level (Firmicutes, Bacteroidota, Synergistota) alongside genus-level variability between locations and among individual containments. Representation of energy metabolism pathways in a subset of samples, specifically methanogenic gene potential, was consistent between individual containments and across depths in both study sites even where compositional taxonomic profiles differed. However, predicted methanogenic gene presence and physicochemical characteristics of stored wastewater, together with management practices, demographics, and containment type did not fully explain measured CH_4_ emission variability. These findings illustrate the complexity of the physicochemical and microbiological processes involved in methanogenesis, and that identifying community structure and/or functional potential alone is insufficient to predict CH_4_ production. The results provide evidence that current assumptions used for interpreting CH_4_ flux measurements from tanks, and subsequent citywide estimates, may not adequately reflect reality. Rather, these findings point to parameters indicative of substrate availability in incoming and stored wastewater and the resulting utilization by methanogens, will improve estimates of CH_4_ production. This has important implications for improving regional GHG inventories and sanitation planning to mitigate emissions.

## 1 INTRODUCTION

Globally, 46% of the population relies on nonsewered sanitation (NSS), and its use is growing faster than sewered connections (WHO & UNICEF, 2025). In urban areas, NSS has increased substantially in the last two decades, driven largely by the use of septic and holding tanks, which has more than doubled compared to the use of pit latrines (WHO & UNICEF, 2025). This trend is especially significant as projections indicate that roughly two-thirds of global population growth will occur in cities by the year 2050 (United Nations, 2025). Unlike centralized sewer networks where wastewater is mixed and conveyed to treatment, in NSS it is stored in individual containments and transported by road to treatment (Strande, 2024). These containments accumulate heterogeneous wastewater from domestic and commercial sources, and include excreta, flushwater, greywater, toilet paper, cleansing products, and occasionally municipal solid waste (Tilley et al., 2014). Septic tanks, common in rural areas, allow partial settling and limited biological degradation, and consist of multi-chamber configurations where effluent infiltrates to a leach field (Bounds, 1997; Lossing et al., 2010; Mahon et al., 2022; U.S. EPA, 2002). In contrast, holding tanks, which are more typical in urban settings and generally consist of a single chamber, serve only for storage prior to road-based transport to treatment or partial overflow to a soak pit (Katukiza et al., 2012; Strande et al., 2023). Recent observations suggest that these containments frequently differ from conventional models used to represent them, with poorly defined or absent stratification and highly variable *in situ* physicochemical properties between individual containments (Maqbool et al., 2024; Shaw et al., 2026; Ward et al., 2019).

To this day, a critical and poorly understood aspect of NSS is the role of stored wastewater as a source of greenhouse gas (GHG) emissions. Septic and holding tanks generate methane (CH₄), a potent GHG, but the magnitude of these emissions remain highly variable across containment types and regions (Diaz-Valbuena et al., 2011; Huynh et al., 2021; Knappe et al., 2022; Moonkawin et al., 2023; Ross et al., 2020; Shaw et al., 2026; Truhlar et al., 2016). Recent studies further highlight substantial heterogeneity in biodegradation, including low biodegradable organic removal rates (Moonkawin et al., 2023). CH_4_ production results from the anaerobic degradation of organic matter, which is inherently complex and variable, reflecting the interplay between containment conditions, community composition, and microbial activity (Shaw and Dorea, 2021; Strande, 2024). As environmental conditions controlling methanogenesis are still not well defined in NSS containments, predicting CH_4_ emissions from stored wastewater remains challenging. Estimates often extrapolate degradation kinetics from process-controlled anaerobic reactors (e.g., with mixing, controlled residence time and temperature) (Batstone et al., 2002) and influent wastewater characteristics from municipal or industrial wastewater treatment plants (Doorn et al., 1997; IPCC, 2019), whereas NSS involves passive storage and periodic emptying for offsite treatment. This reliance on engineered anaerobic reactors as proxies is not well justified and therefore not appropriate for scaling up GHG estimates to regional scales as it is likely obscuring important drivers of CH_4_ emissions that are specific to NSS containments.

Microbial communities within nonsewered wastewater are highly variable across containment types and storage conditions, as reported in field studies conducted in Africa, Asia, and North America. This variability has been attributed to physicochemical factors such as temperature (Connelly et al., 2019; Pussayanavin et al., 2015), organics and solids concentrations (Byrne et al., 2017; Naphtali et al., 2022; Torondel et al., 2016; Ward et al., 2019), as well as containment management practices, configurations, and influent wastewater characteristics (Ijaz et al., 2022; Pradhan et al., 2008; Sam et al., 2025; Smith et al., 2023). Although evidence from Malawi (Smith et al., 2023) and Zambia (Sam et al., 2025) suggests that some taxa are shared across stored nonsewered wastewater in different containment units, the existence of a broadly conserved core community across all NSS containments remains uncertain. Further, the extent to which microbial composition and its variability in stored wastewater impacts metabolic function has been characterized in only a few studies (Naphtali et al., 2022; Sam et al., 2025; Smith et al., 2023) with the majority inferring function from metabarcoding results.

Molecular approaches such as metabarcoding (16S rRNA gene sequencing) when combined with shotgun metagenomics provide a powerful method for characterizing community composition and metabolic potential (Knight et al., 2018). These techniques have been applied extensively in centralized sewered wastewater contexts such as activated sludge and anaerobic digesters to produce globally representative surveys of their microbial communities (Dueholm et al., 2024; Wu et al., 2019) but remain largely underused for NSS. Identifying common functional traits across stored nonsewered wastewater microbiomes would support the development of more accurate models for predicting biodegradation and CH_4_ emissions.

The objective of this study was to characterize the microbial communities in septic and holding tanks and determine how community composition and metabolic potential relate to pathways of biodegradation and GHG emissions. Specifically, we (i) determined the taxonomic composition of microbiomes in stored wastewater; (ii) examined functional potential associated with energy metabolism; (iii) evaluated spatial variation in microbial community structure and functional potential variability within and between containment units, and (iv) examined the relationship between methanogenic genomic potential, point source measurements of CH_4_ emissions, and collected metadata. This integrated approach represents a fundamental first step towards a mechanistic understanding of the processes that drive organic matter degradation that influence CH_4_ emissions during storage of nonsewered wastewater.

## 2 MATERIALS AND METHODS

### 2.1 Study design and sample collection

The samples collected in this study were from 18 septic tanks in rural Southern Coastal British Columbia (BC) and 19 holding tanks in urban Kampala, Uganda as described in detail in Shaw et al. (2026). We leveraged two study sites with comprehensive metadata (e.g., physicochemical characteristics of stored wastewater, management practices, demographics, and technical specifications of containments) and point source *in situ* CH_4_ measurements taken with a flux chamber over 30 minutes, to compare distinct settings and identify common patterns. Ethical approval was obtained from the University of Victoria (Protocol No. 22-0742), the Uganda National Council for Science and Technology (Reg. No. SIR275ES), and the Swiss Federal Institute for Aquatic Science and Technology (Eawag; Policy Directive 16-09).

In Canada, NSS is common in areas not served by municipal sewers, and septic tanks connected to leach fields are the most widely used forms (Environment and Climate Change Canada, 2024). In the province of BC, 20% of households rely on septic tanks for collection and storage of wastewater (Environment Accounts and Statistics Division, 2015). Kampala, Uganda’s most populous city, presents a different but relevant context, as nearly 90% of the population relies on NSS (Kampala Capital City Authority, 2019; Uganda Bureau of Statistics, 2024), including pits and holding tanks connected to soak pits or emptied frequently and transported via road to downstream treatment, with an estimated 15-30% using holding tanks specifically (Musabe and KCCA, 2017; Schoebitz et al., 2016).

Three wastewater samples were collected from each containment: a surface sample excluding scum, a mid-depth sample, and a bottom sample at maximum depth, with a specially designed grab sampler (Shaw et al., 2026). Samples were collected in 1 L polypropylene Nalgene bottles, stored on ice onsite in coolers, and transferred to 4 °C in a refrigerator. Physicochemical analysis and sample preparation for DNA extraction began within 4 h of collection. Samples were homogenized, and triplicates were prepared for microbial analysis by centrifuging 2 mL aliquots at 6,000 × g for 10 min, discarding supernatants, and resuspending pellets in 1 mL RNAlater® (Sigma-Aldrich, Steinheim, Germany). Although RNAlater® is primarily used for RNA preservation, it was employed here to prevent nucleic acid degradation during transport and storage, following a validated modification of the method by Cydzik-Kwiatkowska and Wnuk, 2011 as described in Sam et al. 2025. Preserved samples were stored at −20 °C and air-freighted on dry ice to Eawag (Dübendorf, Switzerland), where they were maintained at −20 °C until DNA extraction. A schematic summary of the sampling and processing workflow is provided in the Supplementary Information (SI) (**Figure S1**).

### 2.2 DNA extraction, library preparation and sequencing

Prior to DNA extraction, samples were rinsed three times with 1× phosphate buffer solution (PBS) to remove RNAlater® following a modified protocol by Griffiths et al. 2000 as described in Sam et al. 2022. DNA was extracted using the DNeasy® PowerSoil® Pro Kit (QIAGEN, Hilden, Germany). Stored wastewater samples from the containments in both study sites were processed for 16S rRNA gene sequencing (n = 102 from 37 containment units at 3 depths, excluding duplicates and blanks), with a subset of 22 samples (from 11 containments for each study site, with 5 containments having 3 depths represented) selected for shotgun metagenomic sequencing. Briefly these 22 samples were selected for their high nucleic acid yield and because they included both depth-profile series and individual representative measurements across containments at both study sites, further details and rationale for sample selection are provided in the SI (**Table S1**). Library preparation and sequencing were outsourced to Biomarker Technologies (BMK) GmbH (Münster, Germany), more details are available in **SI-S2**.

#### 2.2.1 16S rRNA gene amplicon sequencing and analysis

The V3–V4 region of the 16S rRNA gene was amplified and sequenced (paired-end, 2 × 250 bp) on an Illumina NovaSeq 6000 platform for the 102 samples. Raw reads were processed using a standardized pipeline implemented in USEARCH (v11.0.667). Briefly, reads were quality filtered, merged, and trimmed to remove primers and low-quality regions. High-quality sequences were denoised into zero-radius operational taxonomic units (zOTUs) using UNOISE3. These zOTUs were subsequently clustered at 97% sequence identity to generate zOTUs for comparative analyses. Chimeric sequences were identified and removed during processing, and cross-talk was filtered using UNCROSS. Taxonomic classification was performed using SINTAX against the SILVA (v138) reference database. The complete bioinformatics workflow, including quality control parameters, filtering thresholds, and clustering settings, is described in **SI-S3**.

#### 2.2.2 Metagenome sequencing, assembly, and analysis

Metagenomic libraries were prepared using the VAHTS Universal Plus DNA Library Prep Kit and sequenced on an Illumina NovaSeq X platform, generating paired-end reads across the entire subset of 22 samples selected for metagenomic sequencing. Raw reads were quality filtered to remove adapters, low-quality and low-complexity sequences, and potential contaminants, resulting in a high-quality dataset for downstream analysis. *De novo* assembly and subsequent analyses were performed using the Metagenome-Atlas pipeline (v2.18.2). Contig and metagenome-assembled genome (MAG) coverage were calculated based on read mapping, producing 96 high-quality MAGs. Detailed quality control procedures, assembly parameters, and sample-specific sequencing statistics are provided in **SI-S3**.

### 2.3 Data analysis

#### 2.3.1 16S rRNA gene amplicon data analysis

Statistical analyses were performed in R (v4.4.1) (R Core Team, 2024). Details on specific packages and analysis workflows are provided in **SI-S4**. Quality control steps included confirming high reproducibility between technical replicates and assessing potential batch effects between study sites (**SI-S4**). Rarefaction curves are provided in **Figure S4.** Microbial community diversity and composition were analyzed using alpha and beta diversity metrics. Alpha diversity was quantified using Shannon and Simpson indices to assess within-sample richness and evenness. Group comparisons were performed using ANOVA or Kruskal-Wallis tests (α = 0.05), depending on data normality assessed by the Shapiro-Wilk test. Community differences across samples were evaluated using Bray–Curtis and weighted UniFrac dissimilarities, followed by principal coordinate analysis (PCoA) and PERMANOVA (α = 0.05) to test for effects of study site location and containment depth. Differentially abundant taxa between locations were identified at the genus level using ANCOMBC2 (α = 0.05) to account for compositional and sampling biases. To complement these analyses, continuous and categorical random forest regression models were applied, and were treated as exploratory rather than as definitive predictive models, to identify relationships between microbial community member abundance, wastewater and storage characteristics, methanogenesis potential, and measured CH_4_ emissions. Model specifications, validation procedures, and performance metrics are described in **SI-S4**.

Microbial communities from septic and holding tanks in this study were compared to three reference datasets: stored wastewater from pits and holding tanks in Lusaka, Zambia (Sam et al., 2025), the human gut from the Human Microbiome Project (The Human Microbiome Project Consortium, 2012), and anaerobically digested municipal wastewater from the MiDAS 5.3 database (Dueholm et al., 2024) (**SI-S4**). These datasets were selected as they are publicly available and directly relevant to septic and holding tanks, and because few studies have compared microbial communities in stored nonsewered wastewater in such diverse geographical settings. Engineered anaerobic digesters are often treated as comparable to NSS containments, though evidence for this assumption remains limited, while the human gut microbiome represents the primary source of influent material.

#### 2.3.2 Shotgun metagenome data analysis

Taxonomic classification of MAGs was performed using GTDB-Tk (Chaumeil et al., 2019), and functional annotation was conducted with eggnog v5.0 (Huerta-Cepas et al., 2019), from which KEGG Orthology (KO) annotations were derived. These were used to assess pathway completeness and functional diversity. Functional differences between samples (n = 22) were analyzed on KEGG Level 3 energy metabolism pathways using the same beta diversity workflow as for the 16S rRNA gene amplicon data (Bray-Curtis dissimilarities, PCoA, and PERMANOVA implemented in *vegan*). Interpretation focused on KEGG Level 3 to balance functional resolution with annotation reliability and to avoid over-interpretation of sparse mappings at finer scales (Bharti and Grimm, 2021).

Similarity percentages (SIMPER) analysis was used to identify pathways contributing most to differences between study sites and containment depths. In addition, random forest regression was applied to identify impacts of wastewater and storage characteristics. Full details are provided in **SI-S4**.

## 3 RESULTS AND DISCUSSION

### 3.1 Community composition

Microbial communities assessed with 16S rRNA gene sequencing were dominated by three phyla across all containments. In Southern Coastal BC, Firmicutes (39.7% ± 17.7%), Bacteroidota (39.7% ± 16.9%), and Synergistota (7.8% ± 7.1%) together accounted for 87% of the total relative abundance. In Kampala, Firmicutes 47.7% ± 17.3%, Bacteroidota 21% ± 16.2%, and Synergistota 10.2% ± 6.7% accounted for 79% of the total relative community abundance (**Figure 1**; **Table S3**). Taxonomic classification was resolved with sufficient confidence to the genus level, resulting in 77% of sequences being assigned. At the genus level, community composition differed between study sites. In Southern Coastal BC, the three most relatively abundant genera were *Bacteroides* (17.2% ± 12.2%), *Prevotella* (13.1% ± 13.2%), and *Trichococcus* (10.6% ± 15.7%). In Kampala, they were *Clostridium sensu stricto 1* (14.8% ± 12.9%), *Bacteroides* (9% ± 11%), and *Smithella* (8.4% ± 9.7%) (**Figure 1**; **Table S3**). Overall, while community composition was broadly similar at the phylum level, comprising taxa typically associated with anaerobic and facultatively anaerobic metabolisms (Dueholm et al., 2024; Vartoukian et al., 2007), notably high standard deviations and differences in abundance were observed at the genera level.

**Figure 1.**
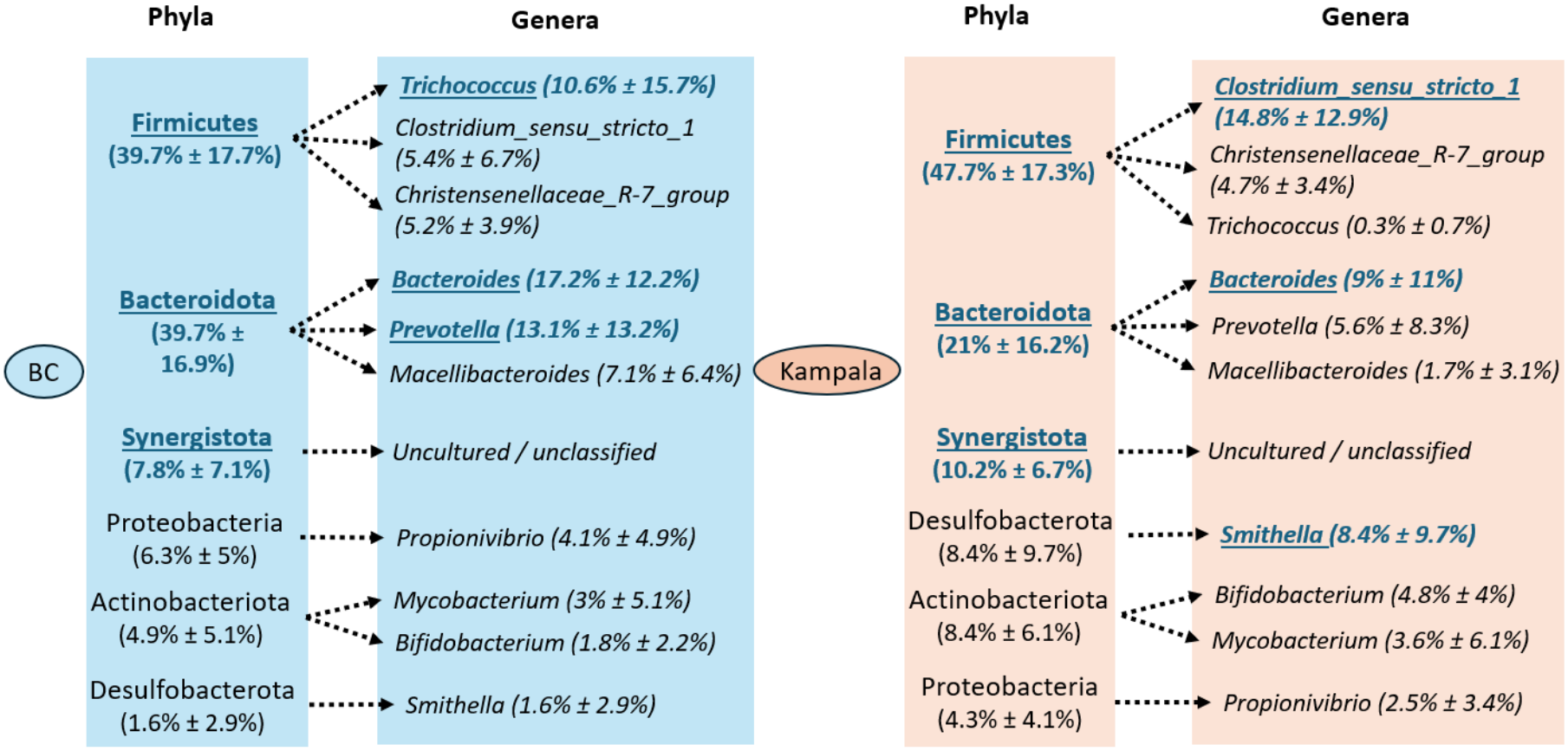
Comparison of bacterial phyla and associated genera with >1% mean relative abundance in containments from Southern Coastal BC (left) and Kampala (right). Underlined text indicates the top three phyla and genera by mean relative abundance at each location.

*Bacteroides, Prevotella* and *Trichococcus*, which were the most relatively abundant in Southern Coastal BC, are involved in facultatively anaerobic fermentation (Hitch et al., 2022; Ueki et al., 2008; Vandewalle et al., 2012). In contrast, Kampala was characterized by more strictly anaerobic taxa, associated with fermentative and syntrophic methanogenic processes (Alou et al., 2018; Dueholm et al., 2024; Embree et al., 2014; Spring et al., 2003). *Bacteroides*, *Prevotella*, *Clostridium sensu stricto 1* and *Smithella* also have been found to be some of the most relatively abundant members in stored wastewater in other NSS containments in Malawi (Smith et al., 2023), Senegal, Tanzania (Ward et al., 2019), Vietnam (Ijaz et al., 2022; Torondel et al., 2016), and Zambia (Sam et al., 2025). Consequently, while broad community structure appears conserved at higher taxonomic levels, local environmental conditions could be driving divergence at the genus level.

### 3.2 Comparison of the microbial community in stored nonsewered wastewater to the human gut and anaerobic digesters

In this study 455 microbial families were identified, of these, 93% were shared between the two study sites, Kampala and Southern Coastal BC, despite their geographical distance. Comparing this study with three additional datasets, including stored wastewater from pits and holding tanks in Lusaka, Zambia (Sam et al., 2025), human gut microbiomes from the Human Microbiome Project (HMP) (The Human Microbiome Project Consortium, 2012), and anaerobically digested municipal wastewater from the MiDAS 5.3 database (Dueholm et al., 2024), identified 14% (63 families) were shared across all four datasets. The greatest taxonomic overlap with this study was observed with stored wastewater from pits and tanks in Lusaka (49%), followed by anaerobically digested municipal wastewater (37%) and the human gut (24%) (**Figure 2A** and **2B**).

**Figure 2.**
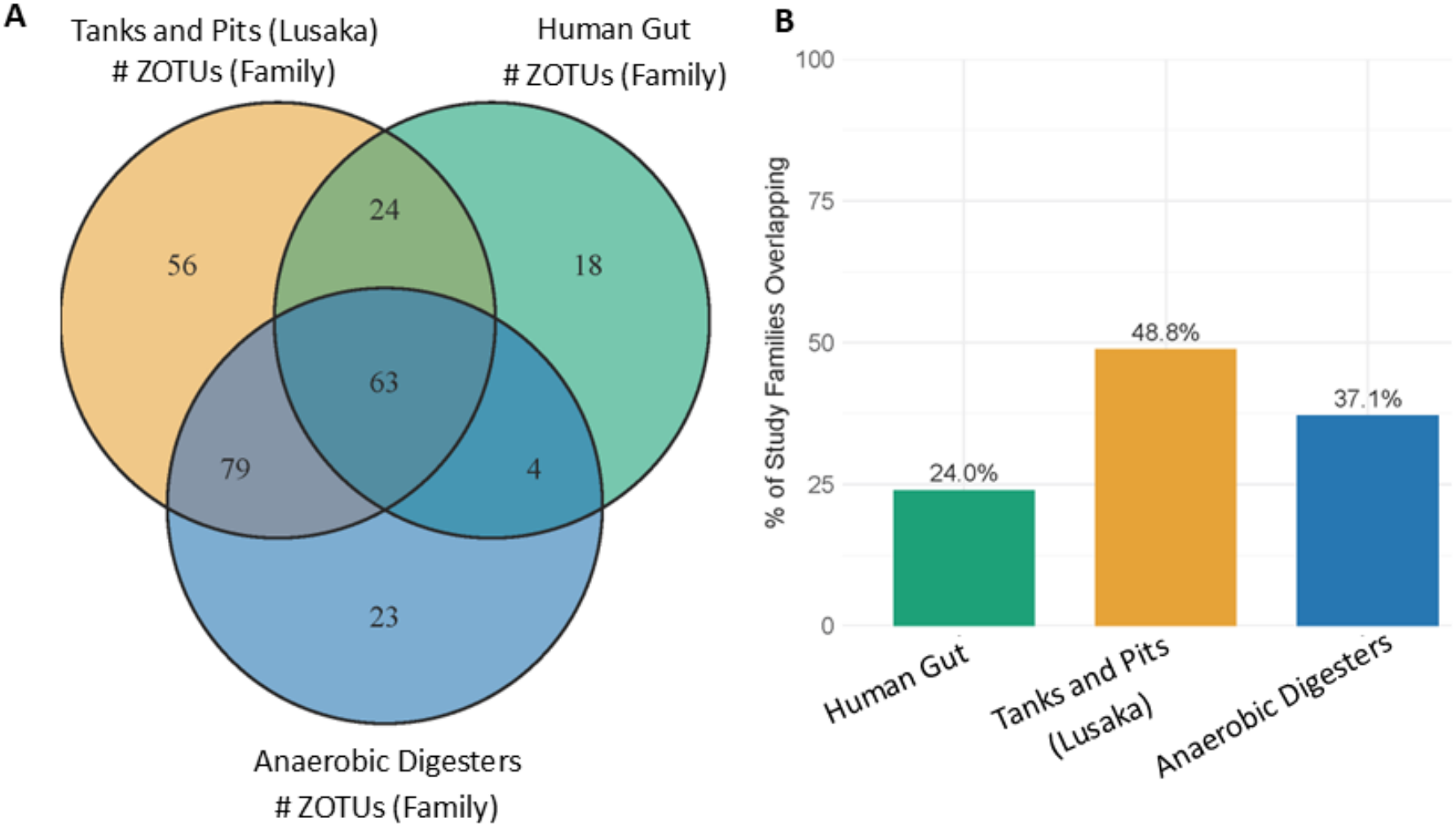
Family-level ZOTU overlap between NSS containments and reference datasets. (A) Venn diagram showing the number of microbial families (zOTUs) shared between this study (total families = 455) and three reference sources: Human Gut (HMP; total overlap = 109), NSS containments from Lusaka (total overlap = 222), and municipal wastewater anaerobic digesters (MiDAS (v5.3); total overlap = 163). (B) Percentage of families in this study overlapping with each reference dataset. Abbreviations: NSS— Nonsewered sanitation; HMP—Human Microbiome Project; MiDAS 5.3—Microbial Database for Activated Sludge.

The high similarity of communities in this study may reflect that only tanks were sampled in our study and no pits, which tend to have less inputs of water from flushwater or greywater (Shaw et al., 2022; Ward et al., 2019). Nonetheless, the relatively high similarity (49%) observed between pits and tanks across distinct regions of eastern Africa, southern Africa, and western North America, suggests the potential of a characteristic core microbial community associated with stored wastewater. This is further supported by recent genus-level comparisons revealing a 55% overlap between pits in Malawi and the pits and tanks in Lusaka, Zambia (Sam et al., 2025; Smith et al., 2023). Notably, Smith et al. also showed that more than half of the identified genera were unique to pits in comparison to municipal activated sludge, anaerobic digesters, and the human gut (Smith et al., 2023).

The 37% overlap observed between stored wastewater from our study and municipal wastewater anaerobic digesters likely reflects the similarity of wastewater derived from human excreta, rather than communities that develop during operation of digesters. Process-controlled anaerobic digesters are designed and operated as continuously stirred reactors with defined hydraulic and solids retention times (Batstone et al., 2002), whereas septic and holding tanks are poorly or not mixed, have highly variable influent wastewater streams, and a potentially substrate-limited environment. This could also be explained by the broad ecological and geographical coverage of the MiDAS 5.3 database, which represents over 280 anaerobic digesters across 196 cities on five continents (Dueholm et al., 2024). It is difficult to elucidate how the HMP dataset is related to populations in Sub-Saharan Africa, as it is geographically limited to fewer than 300 individuals from the United States (The Human Microbiome Project Consortium, 2012), reflective of an underrepresentation of populations from low -and middle-income countries (LMICs) in human microbiome databases in general (Abdill et al., 2022). These results collectively indicate that, while wastewater during storage in containments share some taxa with anaerobic digesters and are likely influenced by inputs from the human gut, they remain compositionally distinct.

### 3.3 Community diversity across study sites and containment depths

Genus-level alpha diversity (Shannon and Simpson indices) was high and did not vary according to location (Kampala or Southern Coastal BC) or containment depths (**Table S4**). In both study sites, Shannon diversity (focused on richness) was 5.5 ±0.6, and Simpson diversity (focused on evenness) was 0.98 ±0.02. These values are comparable to previous reports, including Shannon diversity ∼5 in holding tanks that received domestic wastewater in Nunavut, Canada (Huang et al., 2021) and Shannon 5.51 ± 0.51 and Simpson 0.98 ± 0.02 diversity in stored wastewater in holding tanks in Lusaka (Sam et al., 2025). These results indicate that the within-sample microbial communities were similarly rich and evenly distributed across study sites and depths which additionally suggests a relatively stable core community structure in the different containment units.

Accordingly, within individual containments, microbial communities showed little variation according to depth at the whole community level, as shown in **Figure 3** and confirmed by PCoA ordination of beta diversity metrics, which revealed no significant clustering or differences among top, middle, and bottom layers (PERMANOVA p > 0.05; **Figure 4C** and **4D**; **Table S5**). This uniformity aligns with the physicochemical measurements from the same septic and holding tanks, which showed no significant depth-related gradients in solids, organics or nutrient concentrations (Shaw et al., 2026). This finding challenges the common assumption that stratification occurs in containment units with stored nonsewered wastewater. To date, there has been limited attention paid to microbial community structure in septic tanks or holding tanks, with the few available studies mainly focusing on pits. Findings have been inconsistent, for example, while depth-related variation was found in pits with gut-associated family-level taxa dominating near-surface layers and environmentally derived taxa at depth (Ijaz et al., 2022), uniformity across depth has also been reported at the genus level (Smith et al., 2023). Given that NSS containments are often informally constructed without standardization, and can differ substantially in influent wastewater composition (Strande, 2024), results pertaining to the stratification of microbial communities may not be generalizable to all containment types. However, our results demonstrate that at the whole community level, in sealed, periodically emptied septic and holding tanks receiving mixed blackwater and greywater, microbial communities at the genus level are broadly uniform across depths in two geographically distinct regions.

**Figure 3.**
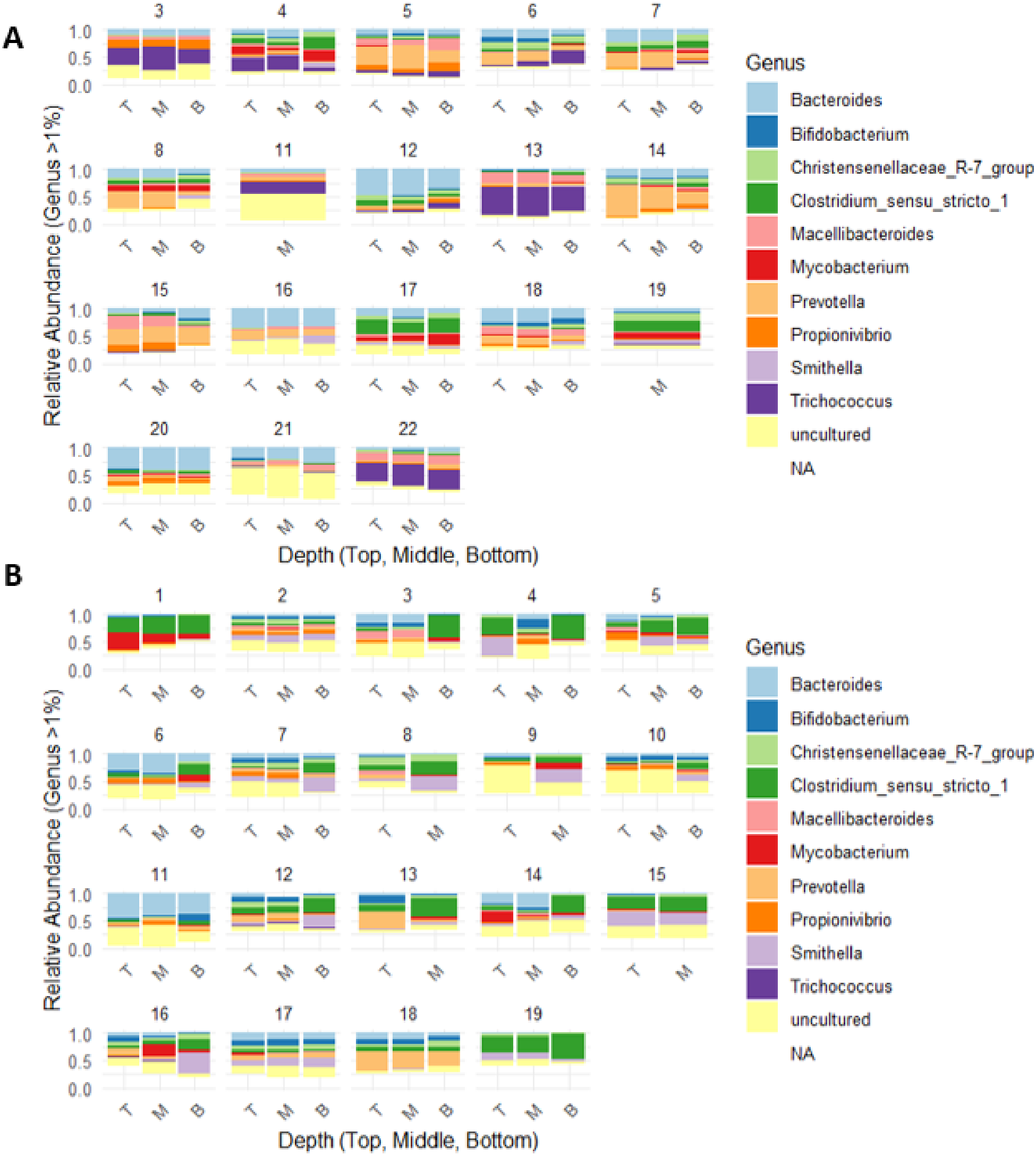
Stacked bar plots showing genus-level composition (>1% mean relative abundance) across individual NSS containments from Southern Coastal BC (Panel A) and Kampala (Panel B), grouped by depth in containment (T = top, M = middle, B = bottom).

**Figure 4.**
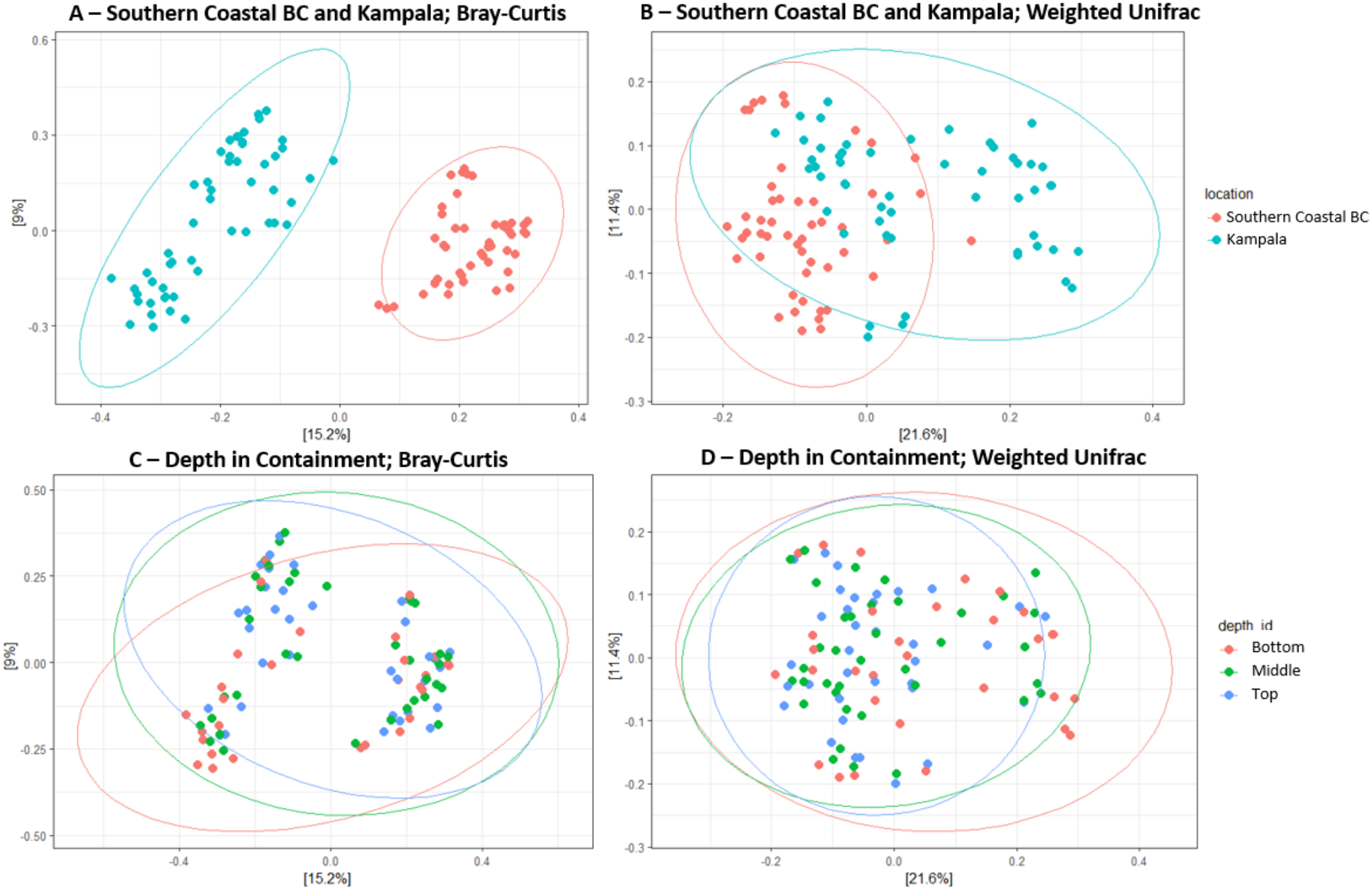
Ordination of microbial communities in NSS containments based on Bray-Curtis (Panels A, C) and weighted UniFrac (Panels B, D) distance metrics. Principal coordinates analysis (PCoA) plots in Panels A and B are colored according to location (Southern Coastal BC vs. Kampala), while Panels C and D are colored according to sampling depth. Ellipses represent the 95% confidence regions for each group, assuming a bivariate normal distribution.

In contrast, overall beta diversity community composition at the genus level differed significantly (PERMANOVA p < 0.05; **Table S5**) between samples from the two study sites. Distinct clustering of septic tanks from Southern Coastal BC and holding tanks from Kampala were confirmed from PCoA ordinations of beta diversity metrics (Bray-Curtis; **Figure 4A** and Weighted UniFrac; **Figure 4B**). Bray–Curtis captures differences in relative abundances without considering phylogeny, whereas Weighted UniFrac incorporates evolutionary relationships. Differential abundance analysis (**Figure S7**) identified key genera driving these differences. *Smithella, Clostridium sensu stricto 1,* and *Bifidobacterium* were more abundant in Kampala, while *Macellibacteroides* were more abundant in Southern Coastal BC, which explains the slightly weaker separation observed with Weighted UniFrac as these genera are all obligate or facultative anaerobes. For example, *Clostridium sensu stricto 1* function as fermenters in human gut environments (Alou et al., 2018) and *Bifidobacterium* produce short chain fatty acids (Turroni et al., 2014; Ventura et al., 2007). *Macellibacteroides* produce acetate in gut and wastewater environments (Jabari et al., 2012), and *Smithella* perform syntrophic propionate oxidation, supplying acetate and H₂ to methanogens (Ariesyady et al., 2007). While relative abundances differed between the two study sites, 84% of genera were shared. Together with the small number of taxa driving the differences, the close phylogenetic relatedness of the communities, and the lack of depth-related change within containments, this indicates that the tanks generally contained broadly similar microbial communities. However, management practices, influent wastewater composition, and *in situ* conditions can still shift the relative abundance of organisms.

### 3.4 Relationships between community composition and stored wastewater characteristics

We used a random forest regression model to identify patterns associated with the wastewater compositional differences, represented as physicochemical, technical and demographic metadata, as it pertains to individual genus abundance. The model explained a moderate proportion of the variation in differentially abundant genera (**Table 1; Figure S9**), although the predictive performance, represented as out-of-bag (OOB) validation accuracy, varied substantially among taxa (46 – 81%), indicating that some genera were more predictable from the measured variables and others were not. The parameters ranked consistently in the top three that were most strongly associated with the differentially abundant genera included cumulative CH₄ production, nutrients (i.e., phosphorus concentrations (TP), nitrogen forms (TKN and TN)) and organic matter indicators (TOC, sCOD, VSS), and technical and demographic indicators (containment depth, wastewater input type, number of users). While these parameters are consistent with known metabolic niches of these differentially abundant genera, where they respond to organic and nutrient gradients while producing fermentation intermediates that serve as precursors for methanogenesis (Alou et al., 2018; Ariesyady et al., 2007; Jabari et al., 2012; Ueki et al., 2008; Ventura et al., 2007), they may also reflect broader regional differences between Southern Coastal BC and Kampala. This interpretation is supported by the multi- and univariate analyses conducted in Shaw et al. 2026 which found that number of users and influent type were significant predictors of variation between Kampala and Southern Coastal BC, and that geographic region explained up to 76% of the observed variation. Therefore, these relationships should be interpreted as correlative rather than causal, and that differences in management practices, climate, containment type, and influent wastewater composition associated with geographic region may contribute to the observed patterns.

**Table 1.**
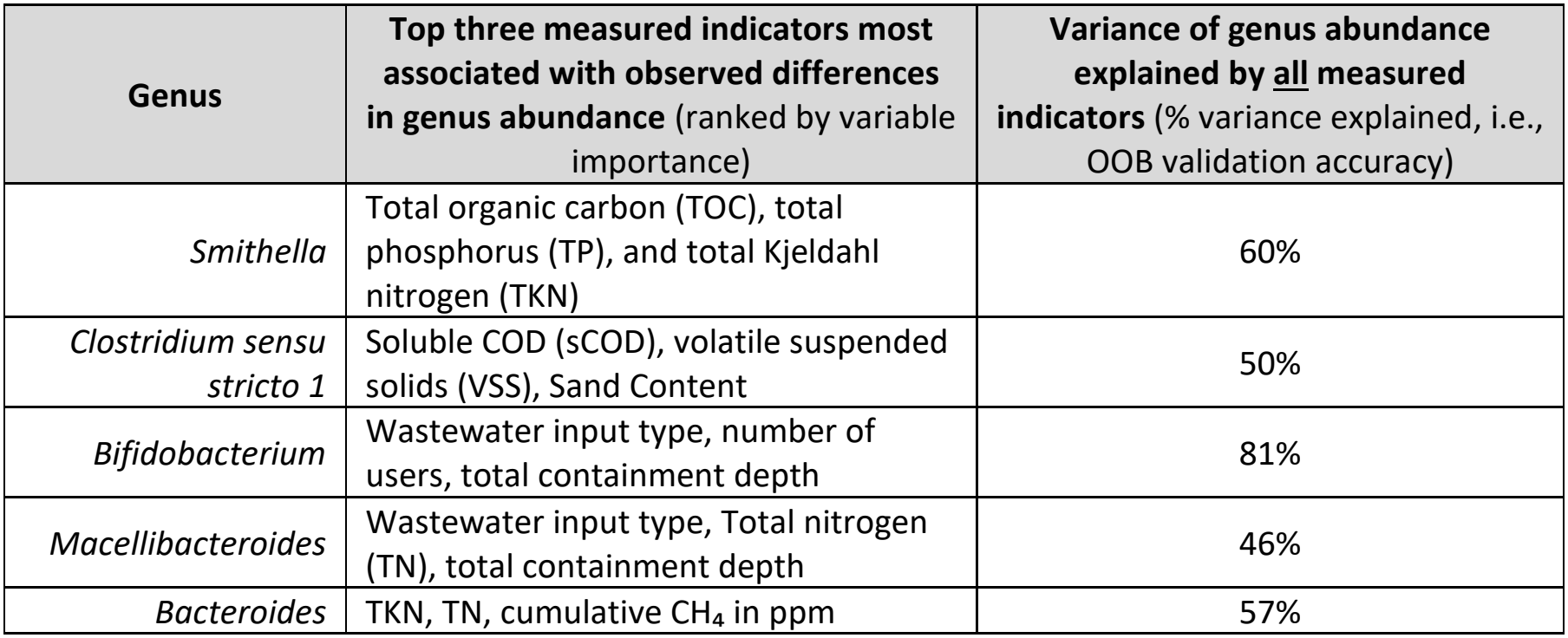
Variance explained by random forest models for differentially abundant genera and top associated measured indicators (stored wastewater characteristics, management practices, technical specifications, and demographic information).

| **Genus** | **Top three measured indicators most associated with observed differences in genus abundance** (ranked by variable importance) | **Variance of genus abundance explained by all measured indicators** (% variance explained, i.e., OOB validation accuracy) |
|---|---|---|
| *Smithella* | Total organic carbon (TOC), total phosphorus (TP), and total Kjeldahl nitrogen (TKN) | 60% |
| *Clostridium sensu stricto 1* | Soluble COD (sCOD), volatile suspended solids (VSS), Sand Content | 50% |
| *Bifidobacterium* | Wastewater input type, number of users, total containment depth | 81% |
| *Macellibacteroides* | Wastewater input type, Total nitrogen (TN), total containment depth | 46% |
| *Bacteroides* | TKN, TN, cumulative CH<sub>4</sub> in ppm | 57% |

*Bifidobacterium*, which was more abundant in Kampala, was the most predictable genus, with 81% of its abundance variation explained by the model. Total containment depth was among its strongest predictors and was also a top predictor of *Macellibacteroides* abundance. These findings suggest that variables such as containment depth may influence the abundance of specific taxa without substantially altering overall community structure. This pattern is consistent with the broader community analyses, which detected differences in overall community composition between study sites but not among depths within individual containments. Instead, much of the variation in microbial composition likely reflects the combined effects of multiple interacting factors influencing substrate availability and microbial interactions. The variable predictive performance across genera and the lack of a single parameter consistently associated with differentially abundant genera suggest that measured physicochemical, technical, and demographic variables shape the abundance of particular taxa rather than acting as drivers of overall community structure.

### 3.5 Potential metabolic activity

The relative abundance of potential energy metabolism pathways reconstructed from the 96 MAGs, from the subset of samples (n=22) previously described in Section 2.2, was consistent among all containments in this study (**Figure 5A**) with no significant variation between individual containments or between study sites (Bray–Curtis PERMANOVA, *p* > 0.05; **Figure S10A** and **B; Table S6**). These patterns emerged from a targeted, higher-resolution scoping analysis designed to complement the broader 16S rRNA gene survey of 11 containments out of the 37 across both study sites. We focused in particular on five containments for which all depths were analyzed together, enabling more detailed reconstruction of metabolic potential. These containments are consistently labeled across **Figure 3** and **Figure 5**, allowing direct comparison between taxonomic composition and inferred functional profiles. Despite clear taxonomic differences between individual containments and study sites (**Figure 5B**), SIMPER analysis further supported this result, as no individual energy metabolism pathway contributed significantly to the Bray–Curtis dissimilarity (0.075, or 7.5%) between study sites (*p* > 0.1; **Table S7**). While exploratory, this integrative approach provides an informative first look at how community structure may relate to metabolic potential in these containments.

**Figure 5.**
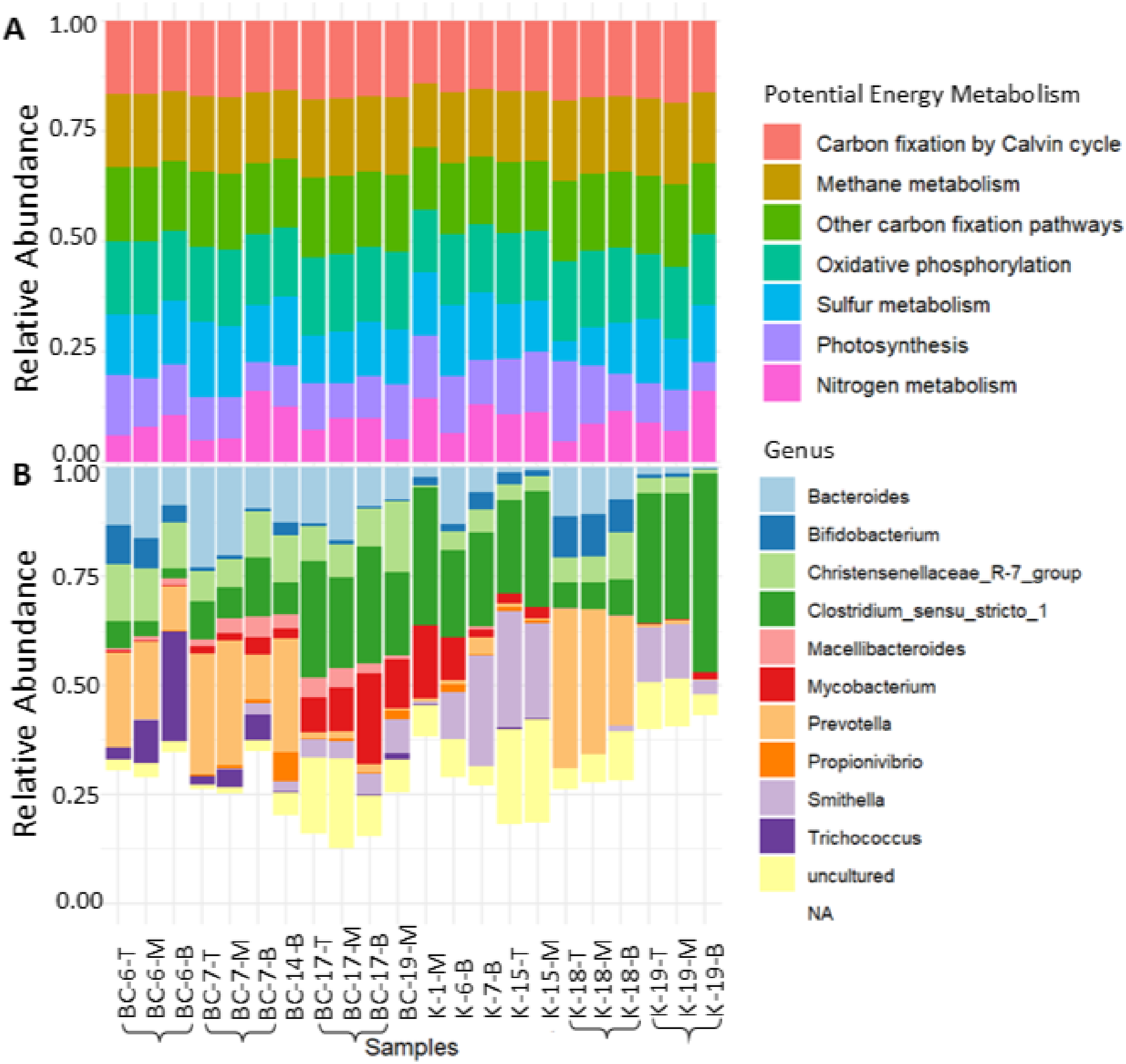
Stacked bar plots showing (A) relative abundances of major energy metabolism pathways derived from metagenomic analysis, and (B) genus-level taxonomic composition (>1% relative abundance) based on 16S rRNA gene sequencing. The x-axis indicates study sites: BC (Southern Coastal British Columbia) and K (Kampala). Numbers correspond to individual containments (see Figure 3), and T, M, and B denote top, middle, and bottom depths, respectively. Brackets indicate containments where all three depths were included in the analysis.

Our analysis revealed that the pathways contributing most to the small difference observed between study sites were nitrogen metabolism (27%), photosynthesis (21%), and sulfur metabolism (20%), while core carbon fixation pathways combined (e.g., Calvin cycle, methanogenesis, other carbon fixation pathways) contributed <25%.

Pathway prediction tools assemble genes from fragmented reads into “complete” pathways. This can result in the overestimation of functional representation.

Furthermore, without metatranscriptomic validation, these pathways are not indicative of activity, and could represent dead or dormant microbes (Prakash and Taylor, 2012). This could explain the unexpected photosynthesis and oxidative phosphorylation pathways. Although a potential source of the photosynthesis metabolism could be due to influences from phototrophic bacteria in the environment (e.g., *cyanobacteria*), also observed in sewered wastewater systems (Romanis et al., 2024), for instance from surface water runoff infiltrating into tanks. These taxa may also enter with organic food waste from kitchen inputs (e.g., food scraps in greywater). Additionally, purple non-sulfur facultative phototrophs (i.e., *Rhodopseudomonas*) have been documented as functional microbes in anaerobic environments, often originating from animal manure inputs (Zhang et al., 2002). Since O_2_ is the final electron acceptor in the majority of oxidative phosphorylation metabolism pathways, it might not be expected in septic and holding tanks, but one could expect microaerobic zones near the surface (Bourgault et al., 2019; Strande, 2024) or due to cracks in linings where facultative aerobes could be respiring. Importantly, this evidence for conserved functional potential contrasts with genus-level compositional differences.

While depth had no significant effect on genus-level taxonomy, it did influence the functional potential profile of energy metabolism pathways (PCoA and Bray–Curtis PERMANOVA, *p* < 0.05; **Figure S10C** and **D; Table S6**). Nitrogen metabolism was identified as the primary contributor (31%) to these differences, with higher relative abundance at bottom depths compared to surface layers (SIMPER Analysis; **Table S8**).

With the relatively small sample size, we cannot rule out that these differences arose by chance. Nonetheless, one possible explanation is community adaptation to localized micro-gradients in ammonia, redox potential, or nutrient availability (Brodersen et al., 2024; Yang et al., 2023), potentially through shifts in metabolic potential without corresponding changes in overall genus-level composition (Fuggle et al., 2025). These apparent functional differences alongside taxonomic uniformity may also reflect methodological differences. The 16S rRNA amplicon sequencing method, used in this study for genus-level analysis, can miss subtle taxonomic shifts that shotgun metagenomics can detect (Abellan-Schneyder et al., 2021). For instance, Naphtali et al. 2022 found that low-abundance genes associated with nitrogen metabolism and identified in septic tanks via shotgun metagenomics, contributed meaningfully to degradation processes. Despite these limitations, the depth-associated variation observed here represents an important finding, and a first step toward understanding the functional and metabolic potential within septic and holding tanks.

### 3.6 Methanogenic gene potential and methane production

The potential for methanogenesis was conserved across septic and holding tanks in both study sites (**Figure 5A**; **Figure S10A**; **Table S6** and **S7**) and across different depths in containment (**Figure 5A**; **Figure S10B**; **Table S6** and **S8**). However, as reported in Shaw et al. (2026), measured cumulative CH₄ emissions from all tanks that had amplicon sequencing preformed varied substantially (672–92,404 ppm), with median household values of 20,150 ppm in Southern Coastal BC and 14,950 ppm in Kampala (Shaw et al., 2026). In fact, a random forest model testing associations between CH₄ metabolism pathway abundance (KEGG level 3 from MAGs, **Figure 5A**) and all measured parameters from section 3.4 for the subset of 22 tanks explained only 9% of pathway variance (OOB error ∼91%) (**Figure S11**). To further examine the relationship between the microbial community, its functional potential, and measured emissions, another random forest model was used to evaluate how variance in taxa based on our 16S rRNA gene analysis from the 37 containment units related to flux chamber measurements of CH_4_ production over 30 mins (Shaw et al., 2026). The model explained 77% of the variance in measured flux (OOB validation accuracy) (**Figure S8**), substantially greater than the predictive power obtained from CH_4_ metabolism pathway abundance alone. The three most influential genera across both study sites, based on variable importance, were *Actinomyces*, a facultative or strict anaerobic fermenter producing acetate, lactate, succinate, and formate (Schaal et al., 2006), *Christensenellaceae R-7 group*, which produces volatile fatty acids (VFAs) such as acetate and butyrate (Rodrigues et al., 2024), and *Aeromonas* which generates short-chain fermentation products (Fernández-Bravo and Figueras, 2020), all of which can support methanogenesis. However, this relationship should be interpreted in light of the response variable, as the models predict short-term flux chamber measurements that provide one time point estimates of CH₄ production and may not capture temporal variability in emissions. The strong association with taxonomic composition could therefore reflect, in part, the larger sample size available for metabarcoding data compared to shotgun metagenomes, while both models remain constrained by the limitations of point source flux measurements. At the same time, it is possible the 16S rRNA gene analysis may have indirectly captured broader ecological processes affecting substrate availability than the shotgun metagenome data, although the small sample size limits the strength of this interpretation. Together, these results suggest that, while methanogenic functional potential is widespread, differences in the representation of taxa that act as intermediaries in methanogenesis pathways, producing substrates for subsequent steps in the process, may contribute to variation in CH₄ emissions.

There was little variation in the relative proportion of methanogenesis marker genes in the metagenomic data, which were broadly detected in the 11 containments where MAGs were analyzed (**Table 2**), further confirming a consistent baseline for methanogenesis. The *mcrA* gene, encoding the alpha subunit of methyl-coenzyme M reductase, which catalyzes the final CH_4_-releasing step in all known methanogenesis pathways (Friedrich, 2005), was detected in 77% of these containments. KEGG pathway reconstructions consistently showed a recurring CH_4_ metabolism signature across samples, even when *mcrA* was not recovered in every MAG, a discrepancy likely driven by both broad KEGG pathway annotations (Kanehisa et al., 2016) and MAG quality (e.g., incompleteness or fragmentation) (Chen et al., 2020) rather than a true absence of methanogenic potential. In contrast, genes for metabolisms that can outcompete methanogenesis for substrates (e.g., sulfate reduction, *dsrA/dsrB*, 14% of samples; nitrate reduction, *narG*, 23% of samples) (Jantharadej et al., 2020; Zheng et al., 2025) were scarce, and the *pmoA* gene for particulate methane monooxygenase was detected in only one sample assigned to the methane-oxidizing family, *Methylomonadaceae* (Deng et al., 2024; McDonald and Murrell, 1997). Such findings suggest limited substrate competition from alternative metabolic pathways and, therefore, little constraint on CH_4_ production.

**Table 2.** Prevalence of predicted methanogenesis pathway marker genes in Metagenome-Assembled Genomes (MAGs)

| **Pathway Type** | **Marker Gene(s)** | **Gene Function<br>and Pathway Role** | **MAGs Containing Gene (n)** | **Samples with Gene Detected** |
|---|---|---|---|---|
| Methanogenesis | Methyl-coenzyme M reductase alpha subunit *(mcrA)* | This gene encodes the alpha subunit of the methyl-coenzyme M reductase, which catalyzes the last step in methanogenesis and is present in all methanogens (Friedrich, 2005). | 7 | 17 (77%) |
| Acetoclastic | CO dehydrogenase/acetyl-CoA synthase *(CODH/ACS)* complex *(cdhA-E)* | Key genes related to acetoclastic methanogenesis by *Methanosarcina* populations (Li et al., 2024) | 8 | 16 (73%) |
| Hydrogenotrophic | Formylmethanofuran dehydrogenase subunits A-D (*fmdA–D* or *fwdA–D)* | All subunits involved in formylmethanofuran dehydrogenase*,* the 1<sup>st</sup> committed step of hydrogenotrophic methanogenesis (Treitli et al., 2023). | 12 | 18 (82%) |
| Methylotrophic | Coenzyme M methyltransferase (*mtaA*) /<br>methanol corrinoid protein (*mtaC*) | Key components of the methanol:coenzyme M methyltransferase system (*MtaABC*), which catalyzes the first steps in converting methanol to methane (Bueno de Mesquita et al., 2023). | 2 | 3 (14%) |

Taxonomic annotation showed that MAGs included many genera carrying *mcrA,* including *Methanosarcina*, *Methanoculleus*, and *Methanobacterium* (Ziganshin et al., 2016). All subunits of formylmethanofuran dehydrogenase, which catalyzes the first committed step in hydrogenotrophic methanogenesis (Treitli et al., 2023), were detected in most samples (82%; **Table 2**), while genes associated with acetoclastic methanogenesis pathways (*CODH/ACS*) (Li et al., 2024), occurred in 73% of samples. In fact *Methanothrix,* which produces CH_4_ from acetate, was the most frequently detected archaeal genus (Zhou et al., 2023). In contrast, methylotrophic pathway marker genes (*mtaA* and *mtaC*) were detected in only 14% of samples, and some were associated with *Methanosarcina mazei*, which is not strictly methylotrophic (Hovey et al., 2005).

Although relative pathway representation does not equate to metabolic activity, the results are consistent with potential syntrophic interactions, in which fermentative microorganisms supply acetate and H₂/CO₂ to methanogens under variable *in situ* conditions (Kotsyurbenko et al., 2004). Overall, we found evidence for the presence of complementary methanogenic guilds, predominantly hydrogenotrophic and acetoclastic, in containments from both study sites.

## 4.0 IMPLICATIONS & CONCLUSIONS

Across Southern Coastal BC and Kampala, nonsewered wastewater in septic tanks and holding tanks have a characteristic microbial community that is distinct from the human gut and anaerobic digesters. Although community composition differed among containments, these differences were driven by a relatively small number of taxa, while the overall communities remained closely phylogenetically related. Together with the lack of depth-related changes within containments, these findings suggest that stored nonsewered wastewater has broadly similar microbial communities, even though management practices and influent wastewater composition may shape *in situ* environmental conditions and influence the relative abundance of individual taxa.

Importantly, despite taxonomic differences, we found no statistically significant differences in the predicted functional potential of energy metabolism pathways among the stored wastewater communities examined. Although this is not evidence of functional uniformity, the similarity in functional profiles indicates a broadly shared methanogenic potential. The observation of similar functional profiles across the distinct NSS settings examined is noteworthy, given the substantial differences in geography, climate, containment type, and wastewater characteristics in this study. This is particularly important because nearly half of the global population is served by NSS, and in urban areas the proportion of people connected to septic and holding tanks is growing faster than the proportion connected to sewers or pit latrines (WHO & UNICEF, 2025; World Bank, 2025).

Building on the limitations of extrapolating short-duration, point-source CH_4_ flux measurements to regional emission dynamics identified in Shaw et al. (2026), the present study investigated whether differences in microbial community structure and functional potential could help explain the observed variability in CH₄ emissions across containments. Although we identified shared microbiome and functional characteristics across containments, these similarities did not explain the substantial variability in measured CH₄ emissions. These findings suggest that, while microbial community structure and functional potential provide insight into the potential methanogenic capacity of these systems, they do not predict realized CH₄ emissions. This interpretation is further supported by our metagenome results that detected genes associated with both acetoclastic and hydrogenotrophic methanogenesis, which together are known to sustain CH₄ production under fluctuating and otherwise substrate-limited conditions (Kotsyurbenko et al., 2004). These results suggest that CH_4_ emissions are driven less by the presence of specific community members and methanogenic potential, than by the variation in influent wastewater characteristics and management practices and the resulting *in situ* physicochemical conditions that regulate microbial activity through substrate availability and inhibition. If short-duration point source measurements with flux chambers are not a reliable method to scale estimates of regional CH₄ emissions (Gómez-Borraz et al., 2025; Shaw et al., 2026), methods should instead focus on readily available organic matter in incoming wastewater, together with *in situ* environmental conditions influencing methanogenesis (Vogel and Strande, 2026). This is in contrast to the IPCC Tier 1 methodology (IPCC, 2019), which rather relies on assumptions derived from process-controlled treatment technologies in sewer-based wastewater treatment plants, including the Anaerobic Digestion Model No. 1 (ADM1) (Batstone et al., 2002). Molecular methods that quantify active metabolic pathways, such as metatranscriptomics, stable isotope probing, and absolute abundance measurements, will be useful for teasing out under which conditions distinct methanogenetic pathways in stored nonsewered wastewater produce CH_4_. Such knowledge could be harnessed to improve predictions of degradation of organic matter and resulting CH_4_ emissions – essential information to support sustainable sanitation planning that can successfully target the most effective mitigation strategies.

## Acknowledgements

The authors acknowledge the University of Victoria, the Swiss Federal Institute for Aquatic Science and Technology (Eawag), and Makerere University laboratory technicians Arielle Garrett, Sylvia Richter, Patrick Kathriner, Karin Beck, and Rita Nakazibwe for their support in sample analysis. We thank research assistants Davis Majara, Alice Gentleman, Eloisa Sia, and Noémie Salzmann for assistance with sample collection and processing. Data produced and analyzed in this paper were generated in collaboration with the Genetic Diversity Centre (GDC), ETH Zurich. The authors also thank Emmanuelle Botté from Manuscribes for editorial support.

## Declaration of generative AI and AI-assisted technologies in the manuscript preparation process

During preparation of this work, the author(s) used Perplexity AI, which is a research-focused search engine that provides citation-backed answers from real-time web searches, for R code troubleshooting, akin to targeted online coding forums (i.e., Stack Overflow). After using this tool, the author(s) reviewed, tested, and edited all code as needed and take full responsibility for the results produced which are presented in this manuscript.

## CRediT Authorship Contribution Statement

K.S. contributed to conceptualization, data curation, formal analysis, investigation, methodology, and visualization, and wrote the original draft. J.C.W. contributed to formal analysis, validation, and the review and editing of the manuscript. C.N. contributed to resources, project administration, validation, and the review and editing of the manuscript. L.S. and C.D. contributed to conceptualization, project administration, resources, supervision, funding acquisition, and the review and editing of the manuscript. All authors reviewed and approved the final version of the manuscript.

