## Supplemental Information File for "Implications for Greenhouse Gas Emissions based on Microbial Communities and Functional Potential in Nonsewered Wastewater during Storage"

**Authorship**

Kelsey Shaw[1,2], Jean-Claude Walser[3], Charles B. Niwagaba[4], Caetano C. Dorea[1], and Linda Strande[2]*

[1]Department of Civil Engineering, University of Victoria, British Columbia, V8P5C2, Canada

[2]Eawag: Swiss Federal Institute of Aquatic Science and Technology, Sandec: Department of Sanitation, Water and Solid Waste for Development, 8600 Dübendorf, Switzerland

[3]Genetic Diversity Centre (GDC), Department of Environmental Systems Sciences at ETH Zurich, 8092, Switzerland

[4]Department of Civil and Environmental Engineering; College of Engineering, Design, Art and Technology; Makerere University, P. O. Box 7062, Kampala, Uganda

***Corresponding Authors:** linda.strande@eawag.ch and caetanodorea@uvic.ca

Pages: 29

Tables: 8

Figures: 11

### Supporting Information

Background and collected sample summary data; summary of DNA extraction library preparation and sequencing methods, data processing, taxonomic assignment and quality control and assurance protocols; additional data analysis methods and results; additional discussion; supplementary references; access to Eawag research data institutional collection (ERIC) repository: (https://doi.org/10.25678/000HD2), and European Nucleotide Archive (ENA) - accession number PRJEB107755: (https://www.ebi.ac.uk/ena/browser/view/PRJEB107755).

### Contents

**1.0 Sample Overview** ... 4

**2.0 DNA Extraction, Library Preparation and Sequencing** ... 8

- 2.1 16S rRNA Gene Amplicon ... 8
- 2.2 Shotgun Metagenome ... 9

**3.0 Data Processing, Quality Control, Clustering and Taxonomic Assignment** ... 9

- 3.1 16S rRNA Gene Amplicon Data ... 9
- 3.2 Shotgun Metagenomic Data ... 10

**4.0 Data Analysis** ... 13

- 4.1 16S rRNA Gene Amplicon Data Analysis ... 13
  - 4.1.1 R Packages ... 13
  - 4.1.2 Quality Control and Assurance ... 13
  - 4.1.3 Taxonomic Annotation ... 14
  - 4.1.4 Comparison with other Human Waste Streams ... 15
  - 4.1.5 Functional Prediction Annotation & Validation ... 15
  - 4.1.6 Alpha Diversity ... 16
  - 4.1.7 Beta Diversity ... 17
  - 4.1.7 Differential Analysis ... 18
  - 4.1.8 Random Forest Model ... 19
- 4.2 Shotgun Metagenome Data Analysis ... 22
  - 4.2.1 R Packages ... 22
  - 4.2.2 Quality Control and Assurance ... 22
  - 4.2.3 Taxonomic and Functional Annotation ... 22
  - 4.2.3 Beta Diversity ... 22
  - 4.2.4 SIMPER Analysis ... 25
  - 4.2.5 Random Forest Model ... 25

References ... 27

### 1.0 Sample Overview

Stored wastewater samples were collected during five months of fieldwork across Canada (Southern Coastal British Columbia, April–June 2023) and Uganda (Kampala, January–February 2024). The dataset encompasses household and commercial containments (i.e., septic tanks and holding tanks), including questionnaire responses, *in situ* physicochemical measurements, and laboratory analyses of additional physicochemical parameters (**Table S1**). Full details on this data set are available at https://doi.org/10.25678/000FPN as published in (Shaw et al., 2026) and include: Containment management practices, demographics, and technical specifications (Questionnaire and *in situ* measurements); Physicochemical parameters (*in situ*, and laboratory analysis); and Point source *in situ* Greenhouse Gas (GHG) Measurements. This study provides 16S rRNA gene amplicon sequencing (all samples, multiple depths) and shotgun metagenomics (subset of samples).

Two Southern Coastal BC sites were excluded due to samples impacted during air transport logistics. Another two Southern Coastal BC sites were excluded as they had modified treatment units installed to aerate the wastewater (Containment IDs: CAN-09 and CAN-10: Sample IDs A019–A024), therefore not representative of the category of septic tanks this study’s scope pertains to which were unmodified septic tanks and holding tanks. PERMANOVA analysis confirmed significant differences across microbial community composition (Bray-Curtis beta-diversity, $p < 0.05$) and physicochemical parameters (Shaw et al., 2026). Household and commercial samples showed no significant alpha or beta diversity differences at the genera-level in terms of microbial community composition and were pooled; separate comparisons were not pursued due to limited commercial containments being sampled. In some cases, three discrete depth samples could not be collected from a containment because either the containment was deeper than the sampling equipment or the stored wastewater was too shallow after recent emptying to allow three separate samples. These rare instances are noted in **Table S1** below.

**Table S1**. Summary of Stored Wastewater Samples Collected

| Sample ID (Containment ID) | Study Site | Establishment | Depth Samples Taken | Samples for 16S rRNA Gene Analysis | Samples for Shotgun Metagenomic Analysis | Rationale for Metagenomics Selection | Notes |
|---|---|---|---|---|---|---|---|
| A1-A3 (3) | Southern Coastal BC | Household | Top, Middle, Bottom | 3 | No | NA | None |
| A4-A6 (4) | Southern Coastal BC | Household | Top, Middle, Bottom | 3 | No | NA | None |
| A7-A9 (5) | Southern Coastal BC | Household | Top, Middle, Bottom | 3 | No | NA | None |
| A10-A12, M1-M3 (6) | Southern Coastal BC | Commercial | Top, Middle, Bottom | 3 | 3 | High nucleic acid yield; Representative of depth profile; commercial establishment | None |
| A13-A15, M4-M6 (7) | Southern Coastal BC | Household | Top, Middle, Bottom | 3 | 3 | High nucleic acid yield; Representative of depth profile; household establishment | None |
| A16-A18 (8) | Southern Coastal BC | Household | Top, Middle, Bottom | 3 | No | NA | None |
| *A19-A21 (9)* | *Southern Coastal BC* | *Commercial* | *Top, Middle, Bottom* | *3** | *No* | *NA* | *Excluded, engineered aerated system (outside of scope)* |
| *A22-A24, M7 (10)* | *Southern Coastal BC* | *Commercial* | *Top, Middle, Bottom* | *3** | *1** | *(see notes)* | *Excluded, engineered aerated system (outside of scope)* |
| A25 (11) | Southern Coastal BC | Household | Composite | 1 | No | NA | Insufficient depth for three depth profile samples. |
| A26-A28 (12) | Southern Coastal BC | Household | Top, Middle, Bottom | 3 | No | NA | None |
| A29-A31(13) | Southern Coastal BC | Commercial | Top, Middle, Bottom | 3 | No | NA | None |
| A32-A34, M8 (14) | Southern Coastal BC | Household | Top, Middle, Bottom | 3 | 1 | High nucleic acid yield; household establishment | None |

| | | | | | | | |
| --- | --- | --- | --- | --- | --- | --- | --- |
| A35-A37 (15) | Southern Coastal BC | Commercial | Top, Middle, Bottom | 3 | No | NA | None |
| A38-A40 (16) | Southern Coastal BC | Household | Top, Middle, Bottom | 3 | No | NA | None |
| A41-A43, M9-M11 (17) | Southern Coastal BC | Household | Top, Middle, Bottom | 3 | 3 | High nucleic acid yield; Representative of depth profile; household establishment | None |
| A44-A46 (18) | Southern Coastal BC | Household | Top, Middle, Bottom | 3 | No | NA | None |
| A47, M12 (19) | Southern Coastal BC | Household | Composite | 1 | 1 | High nucleic acid yield; household establishment | Insufficient depth for three depth profile samples |
| A48-A50 (20) | Southern Coastal BC | Household | Top, Middle, Bottom | 3 | No | NA | None |
| A51-A53 (21) | Southern Coastal BC | Commercial | Top, Middle, Bottom | 3 | No | NA | None |
| A54-A56 (22) | Southern Coastal BC | Household | Top, Middle, Bottom | 3 | No | NA | None |
| A57-A59, M13 (1) | Kampala | Commercial | Top, Middle, Bottom | 3 | 1 | High nucleic acid yield; commercial establishment | None |
| A60-A62 (2) | Kampala | Household | Top, Middle, Bottom | 3 | No | NA | None |
| A63-A66 (3) | Kampala | Household | Top, Middle, Bottom | 4* | No | NA | Bottom depth duplicate[1] |
| A67-A69 (4) | Kampala | Household | Top, Middle, Bottom | 3 | No | NA | None |
| A70-A72 (5) | Kampala | Household | Top, Middle, Bottom | 3 | No | NA | None |
| A73-A75, M14 (6) | Kampala | Household | Top, Middle, Bottom | 3 | 1 | High nucleic acid yield; household establishment | None |
| A76-A78, M15 (7) | Kampala | Household | Top, Middle, Bottom | 3 | 1 | High nucleic acid yield; household establishment | None |

[1] Blanks and duplicates were sent for sequencing for quality control and assurance but not included in reported totals.

| | | | | | | | |
|---|---|---|---|---|---|---|---|
| A79-A81 (8) | Kampala | Household | Top, Middle | 3* | No | NA | Depth exceeded equipment for bottom sample, middle depth duplicate. |
| A82-A83 (9) | Kampala | Household | Top, Middle | 2 | No | NA | Depth exceeded equipment for bottom sample |
| A84-A86 (10) | Kampala | Household | Top, Middle, Bottom | 3 | No | NA | None |
| A87-A89 (11) | Kampala | Household | Top, Middle, Bottom | 3 | No | NA | None |
| A90-A92 (12) | Kampala | Household | Top, Middle, Bottom | 3 | No | NA | None |
| A93-A94 (13) | Kampala | Household | Top, Middle | 2 | No | NA | Depth exceeded equipment for bottom sample |
| A95-A97 (14) | Kampala | Household | Top, Middle, Bottom | 3 | No | NA | None |
| A98-A99, M16-M17 (15) | Kampala | Household | Top, Middle | 2 | 2 | High nucleic acid yield; household establishment | Depth exceeded equipment for bottom sample |
| A100-A102 (16) | Kampala | Commercial | Top, Middle, Bottom | 3 | No | NA | None |
| A103-A105 (17) | Kampala | Household | Top, Middle, Bottom | 3 | No | NA | None |
| A106-A108, M18-M20 (18) | Kampala | Household | Top, Middle, Bottom | 3 | 3 | High nucleic acid yield; Representative of depth profile; household establishment | None |
| A109-A112, M21-M24 (19) | Kampala | Household | Top, Middle, Bottom | 4* | 4* | High nucleic acid yield; Representative of depth profile; household establishment | Bottom depth duplicate[1] |

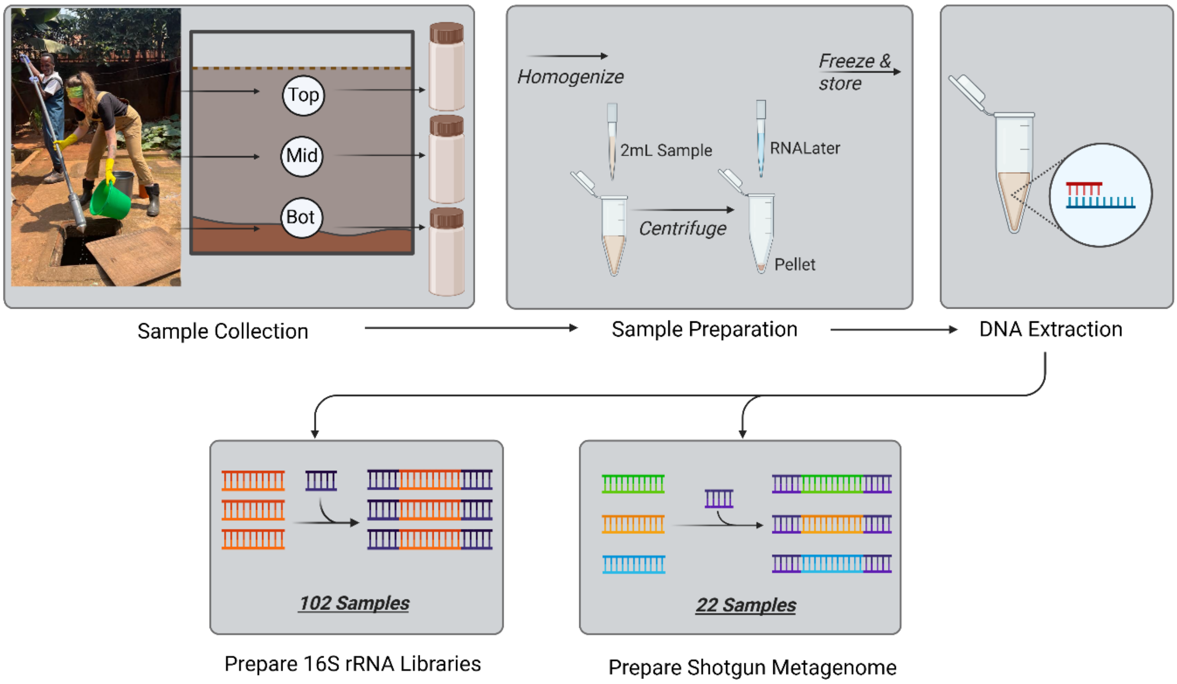

**Figure S1**. Schematic overview of sampling procedure and processing[2]

### 2.0 DNA Extraction, Library Preparation and Sequencing

#### 2.1 16S rRNA Gene Amplicon

Extracted DNA was shipped from Eawag laboratories (Dübendorf, Switzerland) to Biomarker Technologies (BMK) GmbH (Münster, Germany) on ice for downstream processing. Amplification of the V3–V4 region of the 16S rRNA gene was performed on a BL1000 automated PCR system (Revvity Co., Ltd.) using primers 338F (5′-ACTCCTACGGGAGGCAGCAG-3′) and 806R (5′-GGACTACHVGGGTWTCTAAT-3′). PCR amplification was conducted using the KOD FX Neo Kit (TOYOBO, Beijing Biolink Biotechnology, China) under the following conditions: initial denaturation at 95 °C for 5 min; 25 cycles of 95 °C for 30 s, 50 °C for 30 s, and 72 °C for 40 s; followed by a final elongation at 72 °C for 7 min. PCR products were purified using magnetic bead cleanup with VAHTS™ DNA Clean Beads (Nanjing Vazyme Biotechnology Co., Ltd., China) from an OMEGA DNA purification kit. Purified amplicons were subjected to a secondary amplification on a Solexa PCR system under the following conditions: 98 °C for 30 s; 10 cycles of 98 °C for 10 s, 65 °C for 30 s, and 72 °C for 30 s; followed by a final elongation at 72 °C for 5 min. Library quality and fragment size were assessed using 1.8% agarose gel electrophoresis and LabChip GX Touch fragment analysis (PerkinElmer). All libraries met Grade A quality criteria, defined by correct target band size

[2] Icons sourced from BioRender.

(<550 bp), minimal non-specific amplification, sufficient DNA yield for library construction, and successful library generation in a single attempt (≥0.3 μL). Sequencing was performed on an Illumina NovaSeq 6000 platform using a paired-end 2 × 250 bp sequencing strategy.

#### 2.2 Shotgun Metagenome

Extracted nucleic acids were quantified using a NanoDrop 2000 Spectrophotometer (Thermo Fisher Scientific) and Qubit 3.0 Fluorometer (Invitrogen). Nucleic acid integrity was assessed by agarose gel electrophoresis using a Tanon EPS600 electrophoresis system and Tiangen HE-120 tank. Samples were classified as Grade A or B based on quality metrics. Grade A samples fully met library construction requirements, while Grade B samples exhibited mild contamination but remained suitable for sequencing. All samples contained ≥30 ng total nucleic acid, concentrations ≥1 ng/μL, and fragment size distributions centered between 430–530 bp with single, normally distributed peaks. Fragment size and distribution were verified using the Qsep-400 system. DNA fragmentation and end repair were performed using FEA buffer and enzymes under the following conditions: 4 °C for 15 s, 37 °C for 8 min, and 65 °C for 30 min. Adapter ligation was performed, followed by purification using VAHTS™ DNA Clean Magnetic Beads (N411-03). PCR amplification was conducted with an initial denaturation at 95 °C for 3 min; 8 cycles of 98 °C for 20 s, 60 °C for 15 s, and 72 °C for 30 s; followed by a final elongation at 72 °C for 5 min. Adapter sequences used were: Adapter 3: AGATCGGAAGAGCACACGTCTGAACTCCAGTCAC and Adapter 5: AGATCGGAAGAGCGTCGTGTAGGGAAAGAGTGT. Libraries were constructed using the VAHTS Universal Plus DNA Library Prep Kit for Illumina (ND617-02) and sequenced on an Illumina NovaSeq X platform using paired-end 2 × 150 bp chemistry.

### 3.0 Data Processing, Quality Control, Clustering and Taxonomic Assignment

#### 3.1 16S rRNA Gene Amplicon Data

Raw sequence data processing followed a standardized workflow using USEARCH v11.0.667 (Edgar, 2010). The complete data preparation workflow through processing to taxonomic assignment is available in the txt file titled “**16S_workflow**” available in the ERIC repository. Initial data validation confirmed sample integrity and read count consistency across all samples (mean 48,009 ± 125 read pairs per sample, total 5.47 million reads). PhiX sequences and low-complexity regions were removed using default filtering parameters (complexity threshold: 25). Paired-end reads were merged using the Bayesian merger algorithm with minimum overlap of 20 bp and 60% identity threshold. Primer sequences were removed via in-silico PCR with full-length coverage and tolerance for one mismatch. Sequences were quality-filtered using PRINSEQ-lite (minimum mean quality: 20, size range: 400-500 bp, GC range: 30-70%).

High-quality sequences (4.92 million) were processed using UPARSE for 97% OTU clustering (18,001 OTUs) and UNOISE3 for ZOTUs denoising (13,658 ZOTUs, minimum abundance: 7, alpha: 2) (Edgar, 2013, 2016a). Additional ZOTU clustering was performed at 99%, 98%, and 97% identity thresholds for comparison. Chimera detection was performed during clustering with break sensitivity set to -3. Taxa were assigned using SINTAX (Edgar, 2016b) (confidence threshold: 0.85) against SILVA SSU v138 (Pruesse et al., 2007) reference database. Crosstalk filtering was performed using the UNCROSS algorithm. In order to determine the suitability of SILVA SSU (v138), a comparative analysis using the MiDAS (v5.3) (Dueholm et al., 2024) reference taxonomic database, was conducted (**Table S2**). While MiDAS (v5.3) offered broader genus-level coverage, including rare community members, and a higher resolving power, identifying approximately twice as many more distinct genera, its added resolution had little impact on analyses of dominant taxa. Importantly, these differences had no discernible impact on alpha or beta diversity metrics after filtering for taxa representing >1% relative abundance at the genus level so the use of the SILVA database was justified for yielding similar results for abundant taxa and consistent diversity metrics.

**Table S2.** Taxonomic assignment comparison

| Feature | SILVA SSU v138 | MiDAS v5.3 |
| --- | --- | --- |
| Genus-level assignment | 76.6% | 71.5% |
| ZOTUs >99% identity | 66.6% | 74.7% |
| Resolving power (genus-level) | 44.5% | 80.9% |
| Taxonomic congruence | Genus: 63%, Family: 85%, Order: 93%, Phylum: 98%, Domain: 100% | |

#### 3.2 Shotgun Metagenomic Data

Shotgun metagenomic sequencing was performed on a subset of 22 samples (**Table S1**) selected from the larger 16S rRNA amplicon dataset, parsed by study site. Contamination screening on the 290.25 million raw paired-end reads was performed using BWA v0.7.17 and FastQ-Screen v0.15.3 (**Figure S2-A**). Raw reads were quality-filtered and cleaned using fastp v0.23.4, including adapter removal, low-complexity filtering, poly-G trimming, length filtering, and deduplication. Quality filtering yielded 237.50 million clean reads (81.8% retention).

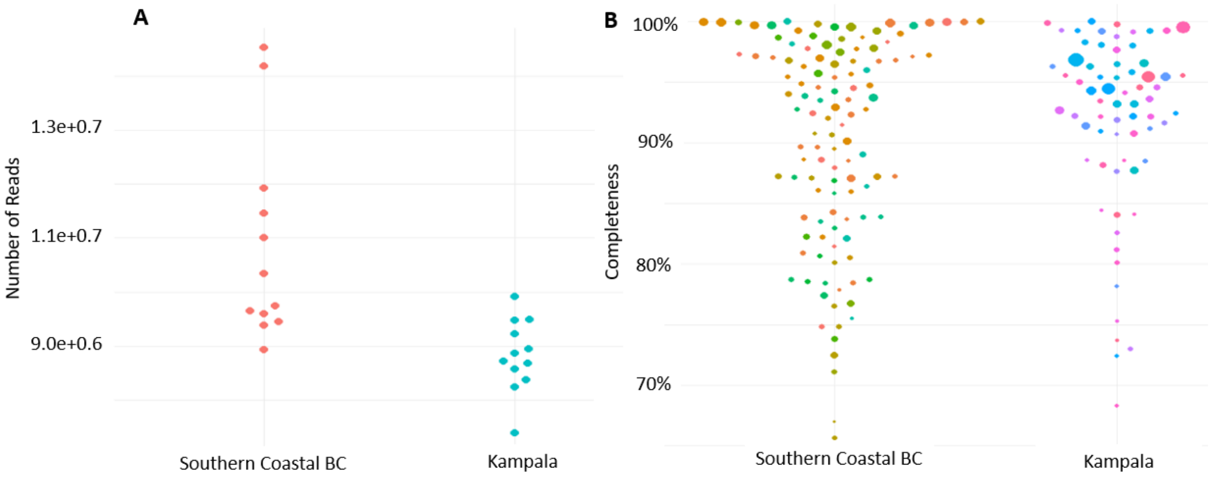

**Figure S2.** Number of cleaned reads per sample (A); MAG Completeness (B)

*De novo* metagenomic assembly and downstream analysis were performed using Metagenome-Atlas v2.18.2 (https://metagenome-atlas.github.io/). Contig coverage and MAG coverage were calculated using SAMtools depth v1.6. Detailed sample identifiers, read counts per sample, and complete bioinformatics parameters are provided in the txt file titled “**META_workflow**” available in the ERIC repository. High-quality reads were assembled using metaSPAdes (Nurk et al., 2017), resulting in 819,659 contigs with an average N50/N90 ratio of 1.5 (range 0.5 – 2.6). In total, 1,324,352 genes were predicted across all contigs using Prodigal for gene prediction (Hyatt et al., 2010). Binning of assembled contigs was performed using Vamb (Kutuzova et al., 2024), followed by refinement with DAS Tool (Sieber et al., 2018). This analysis produced 185 bins, of which 96 were identified as MAGs (**Figure S3**). CheckM2 was employed to evaluate MAG quality (Chklovski et al., 2023), with 71 (74%) classified as high-quality (>90% completeness, <5% contamination) and all 96 achieving a quality score >50, (**Figure S2-B**).

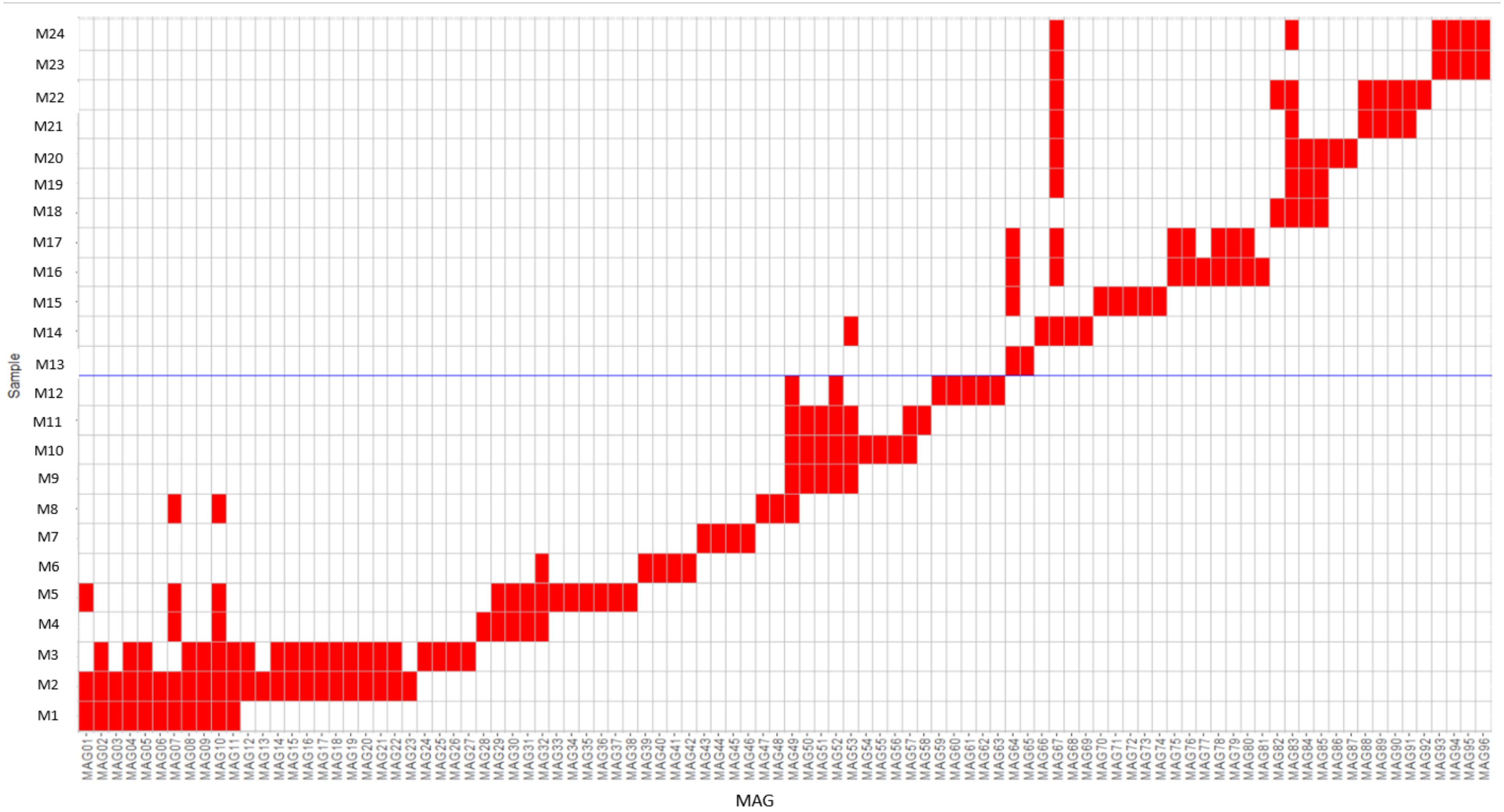

**Figure S3.** MAG Assignment with Southern Coastal BC below blue line and Kampala above

### 4.0 Data Analysis

#### 4.1 16S rRNA Gene Amplicon Data Analysis

##### 4.1.1 R Packages

All analyses were conducted in R version 4.4.1 using packages installed from CRAN and Bioconductor (v3.19). Packages supporting data import, manipulation, and reshaping included readr (2.1.5), dplyr (1.1.4), tibble (3.2.1), tidyr (1.3.1), reshape2 (1.4.4), and the tidyverse (2.0.0) framework (Wickham et al., 2019). Ecological and multivariate statistical analyses of 16S rRNA amplicon data, including distance-based ordination and PERMANOVA, were performed using vegan (v2.7-1) (Oksanen et al., 2025). Differential abundance and association testing were conducted using DESeq2 (1.44.0) and ANCOMBC (2.6.0) (Lin and Peddada, 2020; Love et al., 2014). Visualization and figure refinement were performed using ggplot2 (4.0.0), viridis (0.6.5), scales (1.4.0), and ggvenn (0.1.10), with model outputs and statistical results summarized using broom (1.0.10). Microbiome-specific data structures and workflows were implemented using phyloseq (1.48.0) (McMurdie and Holmes, 2013). Random number generation seeds were used to ensure reproducibility.

##### 4.1.2 Quality Control and Assurance

Technical replicate quality was evaluated using Bray–Curtis dissimilarity on relative-abundance profiles and contextualized against the full distribution of pairwise sample distances using z-scores. Two duplicate pairs were strong technical matches (Bray–Curtis 0.107 and 0.116; z-scores −6.76 and −6.68), whereas one pair was less similar but still below the mean pairwise dissimilarity (Bray–Curtis 0.725; z-score −1.07). Duplicates were removed based on nucleic acid yield.

Samples from Southern Coastal BC and Kampala were processed in separate sequencing runs as a result of the two separate field sampling campaigns. Data was evaluated for batch effects through ZOTU overlap analysis (Wang and LêCao, 2020), which showed that 80.9% of ZOTUs from Southern Coastal BC were shared with Kampala, and conversely 66.4% from Kampala were shared with Southern Coastal BC. Applying reliability filtering, < 0.1% mean relative abundance and <5% prevalence within each location (Nikodemova et al., 2023), demonstrated that low-confidence ZOTUs below these thresholds comprised 23.6% of shared and 2.8% of unique Southern Coastal BC ZOTUs, and 15.6% of shared and 12.3% of unique Kampala ZOTUs, indicating modest batch effects. These primarily affected rare taxa while core community profiles remained comparable. Subsequent analyses applied genera-level filtering of low-abundance taxa to adjust for these effects.

##### 4.1.3 Taxonomic Annotation

ZOTUs were aggregated to the genus level using the R function ‘tax_glom’ from the phyloseq package (McMurdie and Holmes, 2013) based on the high classification success (77%) at this rank (**Table S3**). Taxa with <1% relative abundance were filtered out to focus on dominant community members. Data were then normalized per sample such that relative abundances summed to 1. Rarefaction curves at species- versus genera-level aggregation showed more pronounced plateaus at the genus level (**Figure S4**).

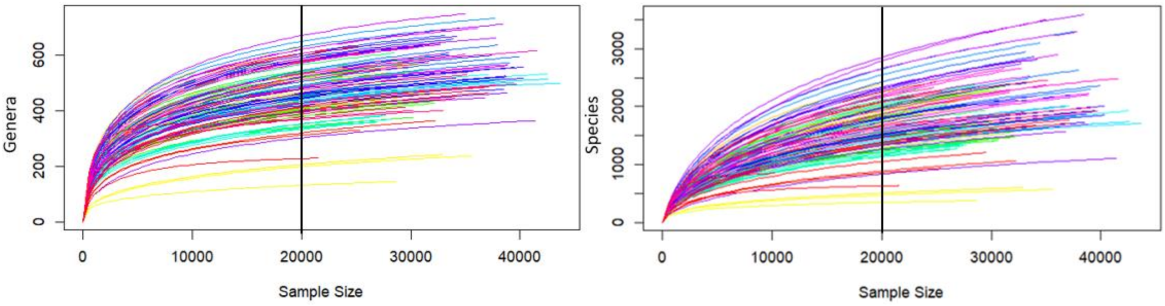

**Figure S4.** Rarefaction curves

**Table S3.** Mean relative abundances and standard deviation of phyla and genera in microbial communities from both study sites.

| Phyla | BC | Kampala | Genera | BC | Kampala |
| --- | --- | --- | --- | --- | --- |
| | **Mean Relative Abundance (>1% ± SD)** | | | **Mean Relative Abundance (>1% ± SD)** | |
| *Actinobacteriota* | 4.9% ± 5.1% | 8.4% ± 6.1% | *Bacteroides* | 17.2% ± 12.2% | 9% ± 11% |
| *Bacteroidota* | 39.7% ± 16.9% | 21% ± 16.2% | *Bifidobacterium* | 1.8% ± 2.2% | 4.8% ± 4% |
| *Desulfobacterota* | 1.6% ± 2.9% | 8.4% ± 9.7% | *Christensenellaceae R-7 group* | 5.2% ± 3.9% | 4.7% ± 3.4% |
| *Firmicutes* | 39.7% ± 17.7% | 47.7% ± 17.3% | *Clostridium sensu stricto 1* | 5.4% ± 6.7% | 14.8% ± 12.9% |
| *Proteobacteria* | 6.3% ± 5% | 4.3% ± 4.1% | *Macellibacteroides* | 7.1% ± 6.4% | 1.7% ± 3.1% |
| *Synergistota* | 7.8% ± 7.1% | 10.2 ± 6.7% | *Mycobacterium* | 3% ± 5.1% | 3.6% ± 6.1% |
| | | | *Prevotella* | 13.1% ± 13.2% | 5.6% ± 8.3% |
| | | | *Propionivibrio* | 4.1% ± 4.9% | 2.5% ± 3.4% |
| | | | *Smithella* | 1.6% ± 2.9% | 8.4% ± 9.7% |
| | | | *Trichococcus* | 10.6% ± 15.7% | 0.3% ± 0.7% |

| | | | | | |
|---|---|---|---|---|---|
| | | | *uncultured* | 6.1% ± 10.3% | 8.9% ± 9.2% |
| | | | *NA* | 4.7% ± 4.5% | 6.7% ± 8.4% |

##### 4.1.4 Comparison with other Human Waste Streams

To compare taxonomic composition between this study’s dataset and published microbiome references, a simple custom Bash script was used to quantify overlap and uniqueness of taxonomic labels at specified ranks. Family level was chosen as it had the most coverage for all four datasets for usable overlap. Reference taxonomy files containing FASTA headers taxonomic annotations and taxonomy files derived from annotated ZOTU count tables, outputs summary statistics, along with lists of taxa shared between, or unique to, the reference and study datasets which included:

(i) a study of NSS containments (pits and tanks) in Lusaka, Zambia, representing stored wastewater in NSS containments (Sam et al., 2025);

(ii) the Human Microbiome Project (HMP), representing the human gut (The Human Microbiome Project Consortium, 2012); and

(iii) the MiDAS 5.3 database, representing anaerobically digested wastewater microbiomes (Dueholm et al., 2024).

##### 4.1.5 Functional Prediction Annotation & Validation

Functional profiles were inferred from 16S rRNA gene amplicon data using Tax4Fun2 and PICRUSt2 (Douglas et al., 2020; Wemheuer et al., 2020). Tax4Fun2 aligned ZOTUs to the SILVA database (≥97% identity) and predicted KO and KEGG pathway abundances, normalized by 16S rRNA gene copy number and enzyme copy number and filtered for >0.1% abundance. PICRUSt2 was run with default settings to generate KO abundances, which were normalized and converted to KEGG pathways in R using the same >0.1% threshold. Across subset of samples where MAGs were generated, Tax4Fun2 and PICRUSt2 showed substantial but incomplete overlap in predicted pathways (paired t-tests or Wilcoxon signed-rank tests, depending on normality, FDR-adjusted $p < 0.05$; **Figure S5-A**), highlighting methodological differences. Validation against the 96 MAGs showed KO overlap but reduced pathway agreement after filtering, indicating limits of 16S-based functional prediction at finer resolution (**Figure S5-B**).

As a result, taxonomic composition was determined using 16S rRNA amplicon sequencing, while functional potential was assessed through shotgun sequencing of the same samples.

The 16S rRNA gene amplicon approach is specifically suited for taxonomic profiling because the 16S gene is universally present in bacteria and archaea, containing both conserved regions that enable the use of universal primers and variable regions that allow species-level discrimination (Clarridge, 2004). In contrast, shotgun metagenomics sequences all genomic DNA in a sample, making it the standard method for assessing functional potential since it captures actual genes involved in metabolic and biochemical processes rather than a taxonomic marker (Sharpton, 2014). Using both methods on the same samples ensures direct comparability between taxonomic and functional data. This dual approach is well established in the microbiome literature (Gilbert et al., 2014), as 16S-based analysis benefits from mature, well-curated reference databases for taxonomic assignment, whereas functional genes can only be characterized with shotgun sequencing. Although shotgun data can be less reliable for taxonomic resolution due to fragmented genomes and uneven coverage, it remains essential for understanding community function.

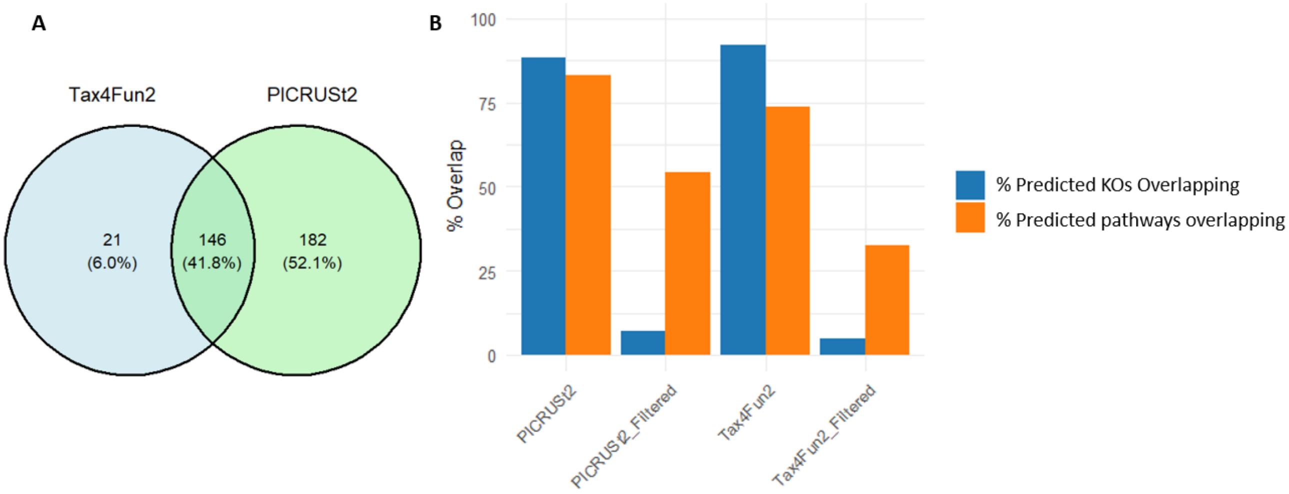

**Figure S5.** Shared predicted KEGG pathways between Tax4Fun2 and PICRUSt2 (>0.1% abundance) (A); Percent overlap of predicted KOs and pathways (Tax4Fun2 and PICRUSt2) with shotgun metagenomic data across filtered (>0.1%) and unfiltered datasets (B)

##### 4.1.6 Alpha Diversity

Shannon and Simpson diversity indices were selected given their lower susceptibility to bias compared to Chao1, ACE, or OTU counts, in the presence of batch effects (Cassol et al., 2025; Qiao et al., 2024). Normality of each alpha diversity metric was assessed using the Shapiro–Wilk test where either a one-way ANOVA or a Kruskal–Wallis test was applied to evaluate differences.

**Table S4.** Mean alpha diversity metrics and standard deviation (Observed OTUs, Shannon, and Simpson indices) across Southern Coastal BC and Kampala (genus level).

| Location | n | Observations (mean ± SD) | Shannon Diversity Index (mean ± SD) | Simpson Diversity Index (mean ± SD) |
| --- | --- | --- | --- | --- |
| Southern Coastal BC | 50 | 1782 (± 407) | 5.5 (± 0.6) | 0.98 (± 0.02) |
| Kampala | 53 | 2228 (± 518) | 5.5 (± 0.6) | 0.98 (± 0.02) |
| Statistical Test | | | ANOVA[1,2] | Kruskal-Wallis[1,2] |
| Significance | | | $p > 0.05$, not significant[1,2] | $p > 0.05$, not significant[1.2] |

[1]Location [2] Depth within Containment

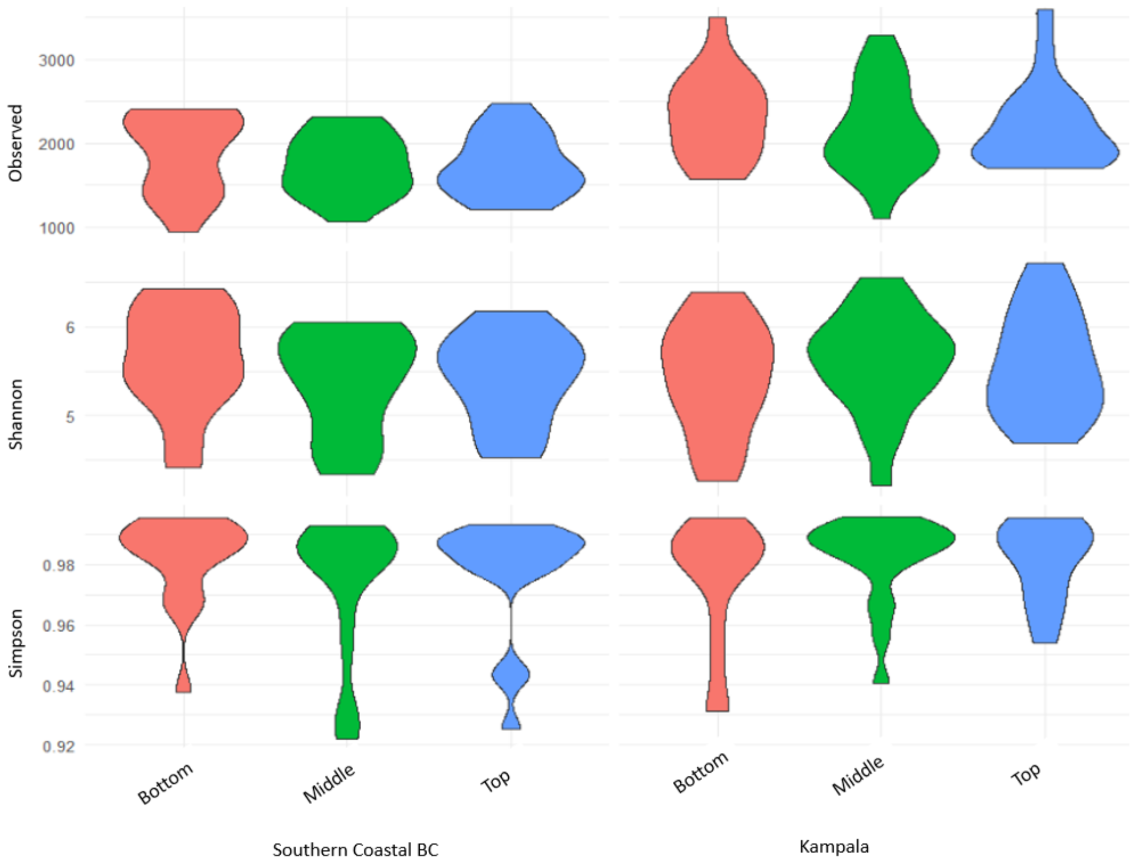

**Figure S6.** Violin plots of alpha diversity (Observed OTUs, Shannon and Simpson) by depth within containment for Southern Coastal BC and Kampala

##### 4.1.7 Beta Diversity

Beta diversity analyses were performed using Bray-Curtis dissimilarity and weighted UniFrac distance matrices, with Bray-Curtis emphasizing abundance-based dissimilarities and weighted UniFrac accounting for phylogenetic relationships between taxa (Kers and Saccenti, 2022). Homogeneity of group dispersions were evaluated and were not significant for depth within containment ($p > 0.05$) for both metrics as well as location for Bray-Curtis but significant, indicating unequal dispersions between Southern Coastal BC and Kampala for Weighted Unifrac ($p < 0.05$), which was accounted for in our interpretation.

**Table S5.** PERMANOVA results for beta-diversity PCoA ordinations

| Distance Metric | Factor Tested | Group Levels | PERMANOVA[1] |
|---|---|---|---|
| Bray-Curtis | Southern Coastal BC vs. Kampala | BC (n=50)<br>Kampala (n=53) | Pseudo-F = 16.6<br>$R^2$ = 0.14<br>***p = 0.001**** |
| | Depth within containment | Top (n=35)<br>Middle (n=37)<br>Bottom (n=31) | Pseudo-F = 0.75<br>$R^2$ = 0.01<br>p = 0.93 |
| Weighted UniFrac | Southern Coastal BC vs. Kampala | BC (n=50)<br>Kampala (n=53) | Pseudo-F = 14.4<br>$R^2$ = 0.12<br>***p = 0.001**** |
| | Depth within containment | Top (n=35)<br>Middle (n=37)<br>Bottom (n=31) | Pseudo-F = 1.2<br>$R^2$ = 0.02<br>p = 0.27 |

[1] Number of permutations = 999; *Significant values bolded.

##### 4.1.7 Differential Analysis

Differential abundance analysis was conducted to identify taxa at the genus level that significantly differed between Southern Coastal BC and Kampala, building on PERMANOVA results indicating compositional differences (**Figure S7**). ANCOMBC2 was selected due to its explicit correction for sample-specific (e.g., sequencing depth) and taxon-specific biases via log-linear regression, with a significance threshold of $\alpha = 0.05$ (Benjamini-Hochberg adjusted p-values) (Lin and Peddada, 2020; Nearing et al., 2022).

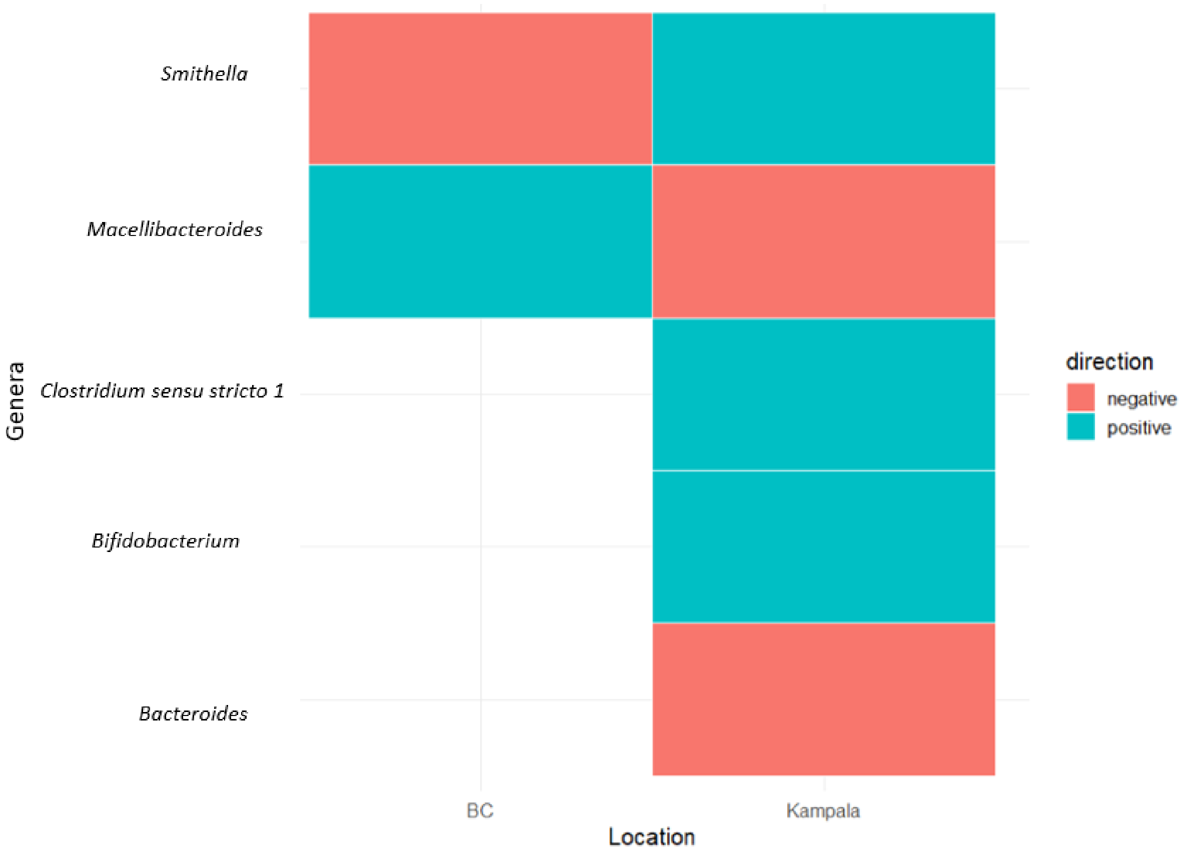

**Figure S7.** Significantly differentially abundant genera in Southern Coastal BC and Kampala

##### 4.1.8 Random Forest Model

To evaluate links between differential genera abundances and physicochemical characteristics, along with management practices, demographics and technical specifications of stored wastewater in the containments, we applied random forest regression (v4.7-1.1) training models using 500 trees (Liaw and Wiener, 2002) with metadata as predictors and genera abundances as responses. Metadata included gas samples, physicochemical measurements, and questionnaire data on containment design and operation (Shaw et al., 2026), excluding parameters with over 5% missing values or confounding with location-specific subsets. Variable importance was ranked yielding top genera associated with *in situ* wastewater and containment characteristic of interest (**Figure S8**). Reverse models used all *in situ* wastewater and containment characteristics as predictors and individual ZOTU relative abundances of differentially abundant genera (listed in **Figure S7**) as continuous responses, with out-of-bag (OOB) mean squared error (MSE) and MSE% of total variance reported as model performance metrics (**Figure S9)**.

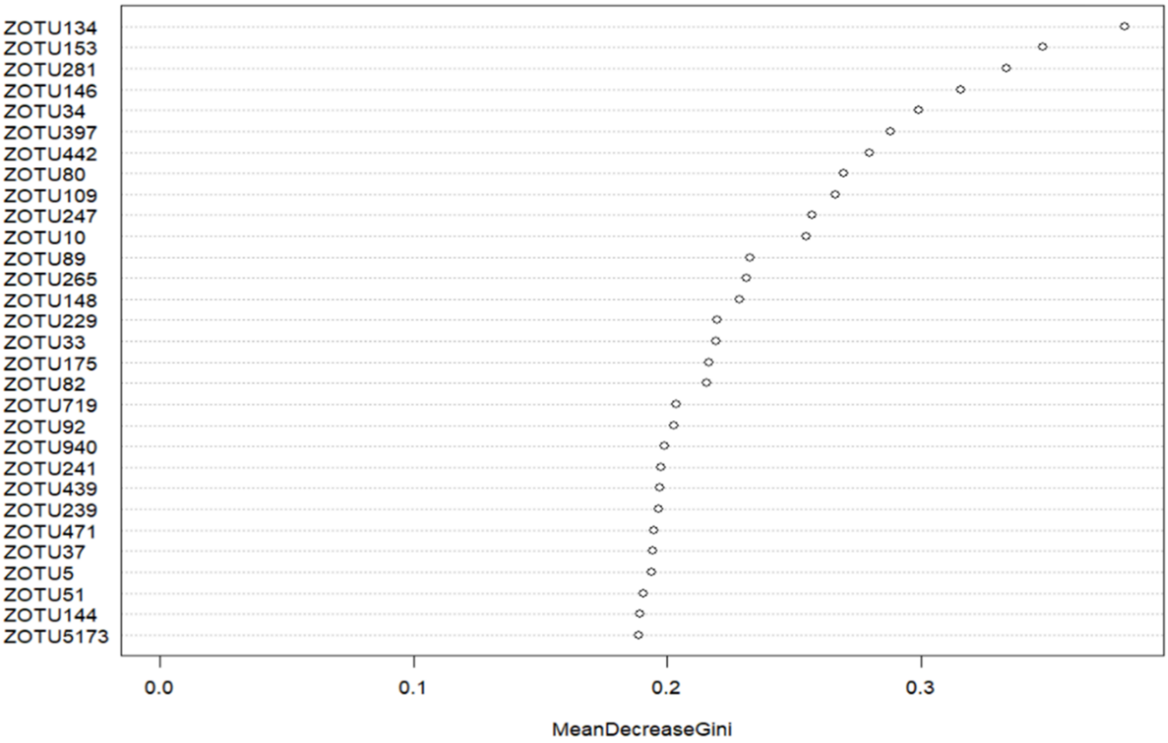

**Figure S8**. Random forest model with genera-level ZOTUs ranked by importance to explain % variation in cumulative $CH_4$ production (77%; OOB error = 0.23).

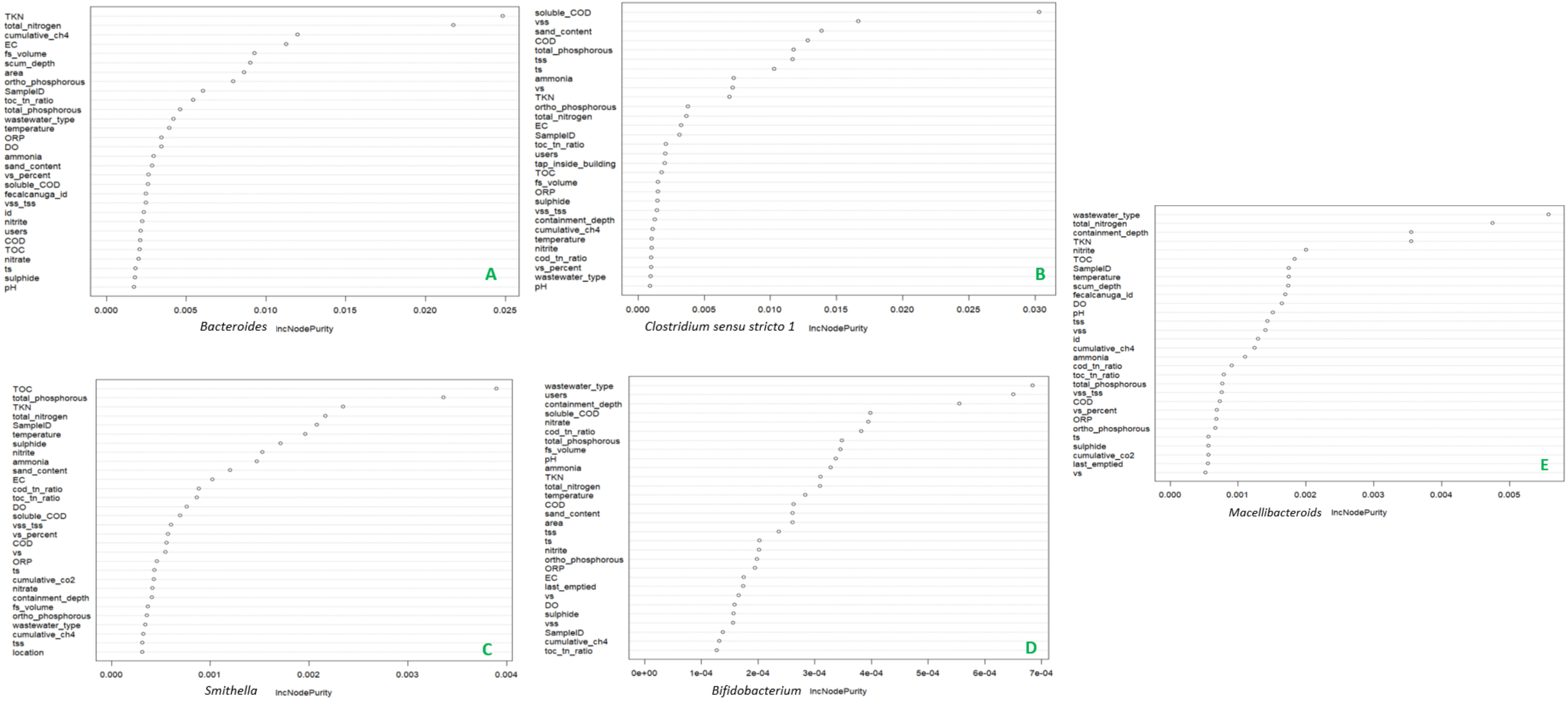

**Figure S9.** Random forest models with physicochemical characteristics, along with management practices, demographics and technical specifications of stored wastewater in the containments ranked by importance for each significantly differentially abundant genera-level ZOTU Panels A-E are: *Bacteroides*, *Clostridium sensu stricto 1*, *Smithella*, *Bifidobacterium*, and *Macellibacteroides*, respectively.

#### 4.2 Shotgun Metagenome Data Analysis

##### 4.2.1 R Packages

In addition to the packages described in **Section 4.1.1**, arrow, rhdf5, and readr, hclust, and dendextend (1.19.1) were employed. Ecological contribution analyses, including similarity percentage (SIMPER) analysis, were conducted using vegan (2.7-1). Visualization of feature distributions and abundance patterns employed ggbeeswarm (0.7.2), while phylogenetic tree visualization and annotation of MAGs were supported using ggtree (3.12.0). Functional annotation and pathway-level analyses were conducted using KEGG-based resources accessed through KEGGREST (1.44.1), ggkegg (1.2.3) and ggpicrust2 (2.5.2), employing default reference databases for pathway mapping and functional inference. Sequence assembly, binning, and primary functional annotation were performed using external tools, with R used for downstream statistical analysis, visualization, and integration of metagenomic results.

##### 4.2.2 Quality Control and Assurance

One sample from a containment with an engineered aerated system installed and one technical replicate, that passed initial QA/QC, were excluded prior to downstream analysis, yielding 22 high-quality samples (11 per study site) for functional and taxonomic profiling.

##### 4.2.3 Taxonomic and Functional Annotation

Taxonomic classification of MAGs was conducted using GTDB-Tk (Chaumeil et al., 2019). All 96 MAGs were classified to the family level, with 89% assigned to the genus level and 35% to the species level. Of these, 82 MAGs were classified as bacteria, and 14 as archaea. Functional annotation was performed using eggNOG5.0 (Huerta-Cepas et al., 2019) identifying 38,304 total KEGG modules across samples, of which 398 were unique. Pathway completeness and diversity were evaluated from these KO annotations and KEGG pathway identifiers were assigned using KEGGREST (v1.44.0) (Tenenbaum and Maintainer, 2021). Downstream analysis focused on energy metabolism pathways. Pathway composition within energy metabolism was normalized per sample.

##### 4.2.3 Beta Diversity

Beta diversity analyses were performed using Bray-Curtis dissimilarity to assess energy metabolism pathway (KEGG level 3) relative abundances using PCoA in addition to hierarchical clustering using Ward's minimum variance method (Ward Jr., 1963). Results are shown in **Figure S10** and **Table S6**.

**Table S6.** PERMANOVA results for beta-diversity PCoA ordinations of energy metabolism pathways

| Distance Metric | Factor Tested | Group Levels | PERMANOVA[1] |
| --- | --- | --- | --- |
| Bray-Curtis | Study site | BC (n=11)<br>Kampala (n=11) | Pseudo-F = 0.97<br>$R^2$ = 0.05<br>p = 0.4 |
| | Depth within containment | Top (n=6)<br>Middle (n=8)<br>Bottom (n=8) | Pseudo-F = 2.6<br>$R^2$ = 0.2<br>***p = 0.04**** |

[1] Number of permutations = 999; *Significant values bolded.

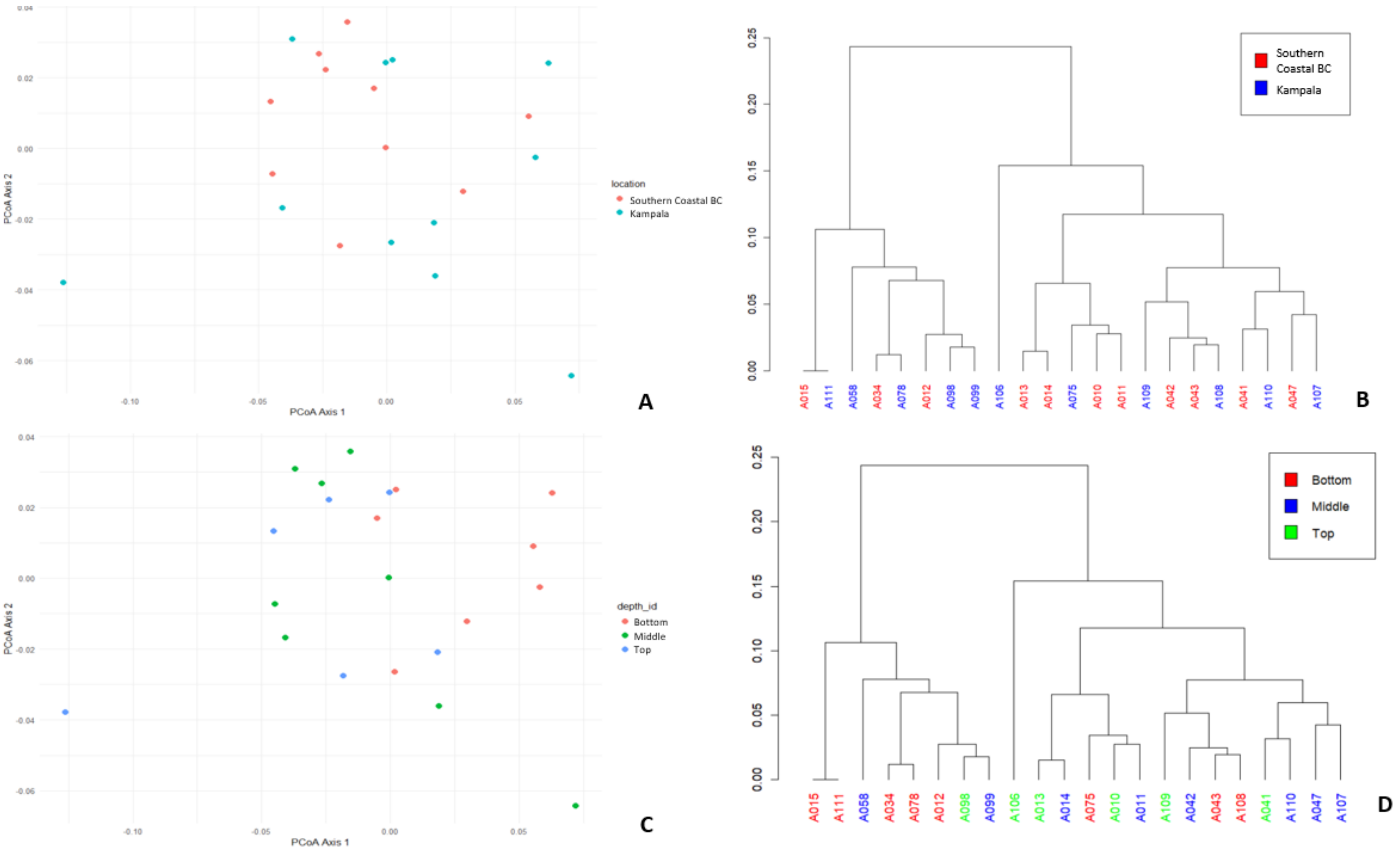

**Figure S10.** PCoA of energy metabolism pathways between study sites (A), with dendrogram (B), and PCoA of energy metabolism pathway by depth in containment (C) with dendrogram (D).

###### 4.2.4 SIMPER Analysis

We used SIMPER analysis to do a comparison between BC and Kampala (**Table S7**) as well as depths in containment (top vs bottom) (**Table S8**), since we saw the most, statistically significant, hierarchal clustering difference between these two levels from **Figure S10**. In order to estimate how much that pathway contributes to the average Bray–Curtis dissimilarity.

**Table S7**. SIMPER analysis of KEGG level-3 metabolic pathways showing contributions to the average Bray–Curtis dissimilarity between study sites.

| Pathway | Average Contribution | % contribution | Cumulative % | Mean (Southern Coastal BC) | Mean (Kampala) |
| --- | --- | --- | --- | --- | --- |
| Oxidative phosphorylation | 0.00602 | 8.0 | 8.0 | 0.1686 | 0.1615 |
| Carbon fixation by Calvin Cycle | 0.00584 | 7.8 | 15.8 | 0.1686 | 0.1663 |
| Other carbon fixation pathways | 0.00584 | 7.8 | 23.6 | 0.1686 | 0.1663 |
| Methane Metabolism | 0.00584 | 7.8 | 31.4 | 0.1686 | 0.1663 |
| Nitrogen Metabolism | 0.02040 | 27.2 | 58.6 | 0.0865 | 0.1020 |
| Photosynthesis | 0.01591 | 21.2 | 79.8 | 0.1015 | 0.1163 |
| Sulfur metabolism | 0.01501 | 20.0 | 99.8 | 0.1375 | 0.1214 |

**Table S8**. SIMPER analysis of KEGG level-3 metabolic pathways showing contributions to the average Bray–Curtis dissimilarity between Top and Bottom layers in containment.

| Pathway | Average Contribution | % contribution | Cumulative % | Mean (Top) | Mean (Bottom) |
| --- | --- | --- | --- | --- | --- |
| Nitrogen metabolism | 0.02650 | 31.0 | 31.0 | 0.0703 | 0.1198 |
| Photosynthesis | 0.01814 | 21.2 | 52.2 | 0.1227 | 0.0939 |
| Sulfur metabolism | 0.01708 | 20.0 | 72.2 | 0.1220 | 0.1387 |
| Oxidative phosphorylation | 0.00599 | 7.0 | 79.2 | 0.1676 | 0.1619 |
| Carbon fixation by Calvin cycle | 0.00596 | 7.0 | 86.2 | 0.1725 | 0.1619 |
| Other carbon fixation pathways | 0.00596 | 7.0 | 93.2 | 0.1725 | 0.1619 |
| Methane metabolism | 0.00596 | 7.0 | 100.0 | 0.1725 | 0.1619 |

###### 4.2.5 Random Forest Model

To evaluate links between physicochemical characteristics, along with management practices, demographics and technical specifications of stored wastewater in the containments and relative abundance in $CH_4$ metabolism KEGG level 3 pathways, we applied random forest regression (v4.7-1.1) with metadata as predictors and $CH_4$ metabolism pathway relative abundances as responses, training models using 500 trees. **Figure S11** demonstrates the relationship.

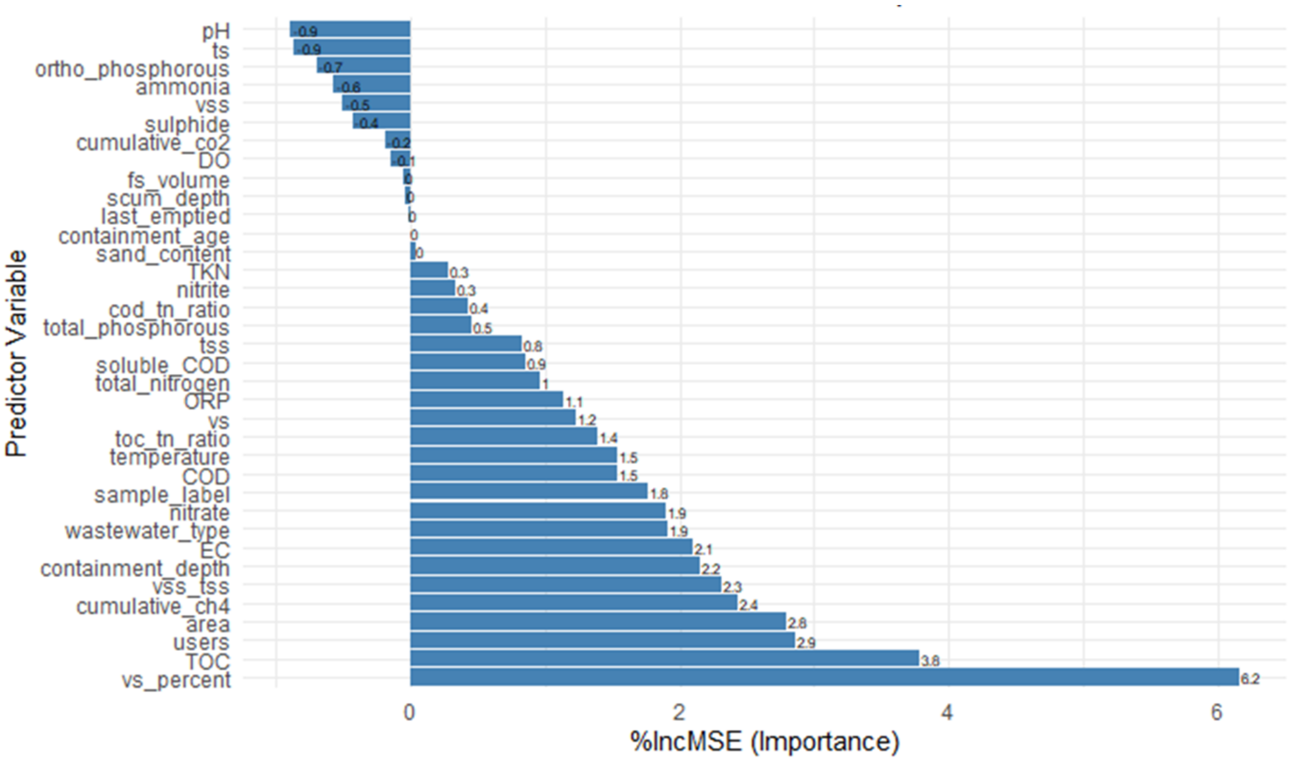

**Figure S11.** Random Forest variable importance plot for predicting methane metabolism relative abundance. The bar lengths represent the increase in mean squared error (%IncMSE)
